# Molecular mechanisms driving the Arctic E22G-induced amyloidogenicity switch between Aβ40 and Aβ42

**DOI:** 10.64898/2026.11.26.769334

**Authors:** Ashish Kumar Agrahari, Feng Ding

**Affiliations:** Department of Physics and Astronomy, Clemson University, Clemson, South Carolina 29634, United States

**Keywords:** Aβ40 and Aβ42 isoforms, amyloidogenicity, Arctic E22G mutation, parallel in-register β-sheet, amyloid nucleation, electrostatic frustration

## Abstract

Amyloid fibrils formed by amyloid-β (Aβ) in Alzheimer’s disease (AD) are characterized by parallel in-register (PAIR) interpeptide β-sheets. Although Aβ42 is more amyloidogenic than the more abundant Aβ40 isoform, the familial Arctic E22G mutation disproportionately enhances the amyloidogenicity of Aβ40, effectively reversing this relationship. To uncover the molecular mechanisms underlying this differential response, we systematically compared the monomeric conformational ensembles and dimerization dynamics of both wild-type (WT) and E22G mutant Aβ40 and Aβ42 using long-timescale atomistic discrete molecular dynamics simulations with enhanced sampling by replica permutation. We found that the propensity to form extended inter-peptide PAIR alignments in dimerization recapitulates the relative amyloidogenicity of the four Aβ variants. Our results reveal an isoform-dependent balance between electrostatic frustration near residues 22–23 and the stabilizing interactions gained upon productive PAIR assembly. In WT Aβ42, the two additional C-terminal residues promote formation of an extended conformation spanning the central hydrophobic core (CHC) and adjacent sequence. Upon PAIR alignment, the resulting backbone hydrogen bonds and hydrophobic contacts provide sufficient stabilization to compensate for unfavorable electrostatic interactions involving E22 and D23. In contrast, Aβ40 forms shorter β-strands within CHC and more frequently adopts off-register parallel or antiparallel intermolecular β-sheets, making electrostatic frustration a greater barrier towards productive PAIR assembly. Neutralization of E22 by the Arctic E22G mutation therefore lowers this barrier more strongly in Aβ40 than in Aβ42, providing a molecular explanation for the mutation-induced reversal of their relative amyloidogenicity. Together, these results establish an isoform-dependent mechanism by which β-strand preorganization modulates the impact of electrostatic frustration on early Aβ assembly and support PAIR alignment as a structural reaction coordinate for characterizing fibril-nucleating interactions.

## Introduction

Alzheimer’s disease (AD), the leading cause of dementia worldwide, is neuropathologically characterized by extracellular amyloid plaques and intracellular neurofibrillary tangles.^1–3^ Amyloid plaques are primarily composed of amyloid-β (Aβ) peptides, 37–43 residue fragments generated by sequential proteolytic cleavage of the amyloid precursor protein (APP) by β- and γ-secretases.^4^ Among the multiple isoforms produced, Aβ40 and Aβ42 are the most abundant, differing only by two additional C-terminal residues (Ile41 and Ala42) in Aβ42.^5^ Despite this minimal sequence difference, Aβ42 exhibits substantially higher aggregation propensity, greater enrichment in insoluble parenchymal plaques, and enhanced neurotoxicity relative to Aβ40,^6,7^ although Aβ40 is produced at substantially higher levels, with a reported 9-11 times in abundance.^8^ How these two additional residues give rise to such markedly divergent aggregation behavior remains incompletely understood.^9^

Mature Aβ fibrils from both major isoforms are usually polymorphic but, like fibrils of many other amyloid proteins, adopt the common cross-β architectures, with adjacent peptides forming <u>pa</u>rallel in-register (PAIR) β-sheets, as established by solid-state NMR^10,11^ and cryo-electron microscopy.^12^ However, the structural dynamics that precede fibril formation, particularly the transition from monomers to aggregation-competent oligomer species, remain poorly understood. Such primary nucleation requires the emergence of ordered, fibril-compatible structures from heterogeneous peptide ensembles, and the free energy cost associated with this structural reorganization contributes to the nucleation barrier. Secondary nucleation, the catalytic generation of new aggregates on the surface of existing fibrils, can also promote the production of toxic oligomers.^13,14^ Sequence-dependent changes that increase the accessibility or stability of fibril-compatible oligomeric states may therefore alter amyloidogenicity by changing the conformational cost of productive intermolecular organization.

Early spectroscopic studies suggested that Aβ40 and Aβ42 adopt broadly similar disordered conformational ensembles in solution.^15^ More detailed measurements combining homonuclear NOESY NMR with molecular dynamics simulations revealed distinct β-structure populations in the two monomer ensembles. Aβ42 preferentially populated an antiparallel β-hairpin involving the central hydrophobic core (CHC, residues 17–21) and residues 29–36, whereas Aβ40 more often sampled an alternative CHC interaction involving residues 9–13.^16^ These findings support the hypothesis that differences in amyloidogenicity arise, at least in part, from differences in monomeric conformational sampling. Computational studies using discrete molecular dynamics (DMD) further showed that Aβ42 adopts a distinctive C-terminal turn structure centered at G37–G38 that is absent in Aβ40, contributing to enhanced long-range intramolecular coupling and structural pre-organization.^17^ Systematic mutational and truncation analyses further show strong sensitivity of Aβ nucleation to the extreme C-terminal region, supporting an important structural role for residues 41–42 in the nucleation-competent conformations.^18^ Together, these studies indicate that the two additional C-terminal residues substantially alter the conformational landscape of Aβ42 and may facilitate fibril-competent assembly. However, how these monomeric structural differences translate into distinct fibrillization propensities of Aβ40 and Aβ42 remains unresolved.

Familial mutations within the Aβ sequence provide valuable probes of aggregation mechanisms because they often accelerate fibrillization and cause early-onset AD through sequence and structurally specific perturbations.^19–21^ Among them, the Arctic mutation (E22G) is particularly informative. In Aβ42 fibrils, Glu22 is surface-exposed adjacent to the CHC and has been proposed to regulate access to the hydrophobic patch formed by Val18 and Ala21.^22^ Substitution by glycine removes a bulky charged side chain, eliminates one negative charge, and increases local backbone flexibility, making E22G a compound perturbation with consequences beyond simple electrostatics. Structural studies of Arctic Aβ fibrils have further suggested that E22G promotes fibrillization by reducing unfavorable electrostatic interactions near residues 22–23 and facilitating additional intermolecular hydrogen bonding.^23,24^ Under conditions reflecting the physiological excess of Aβ40 over Aβ42, E22G Aβ40 can fibrillize first and can act as the initiating species for subsequent cross-seeding, suggesting an important role of Aβ40 in Arctic familial AD.^23^ Structural studies also revealed distinct E22G fibril architectures,^23,24^ while recent experimental and computational studies identified a residue-22-centered NH–π interaction in monomeric E22G Aβ40,^25^ demonstrating that the mutation perturbs Aβ structure at multiple stages of aggregation. However, prior computational studies have focused mainly on monomers or mature fibrils, leaving unresolved how E22G alters early-stage intermolecular association, and importantly, why removal of the same negative charge has a greater amyloid-promoting effect on Aβ40 than on Aβ42. Thus, two closely related mechanistic questions remain: how do two extra residues contribute to greater amyloidogenicity of WT Aβ42 over WT Aβ40, and how does E22G alter this sequence dependence to favor Aβ40?

Here, we address these questions using atomistic DMD simulations^26^ to characterize the monomer conformational ensembles and dimerization dynamics of Aβ40 and Aβ42, with and without the E22G mutation. To access longer timescales relevant to conformational changes associated with early fibril assembly, we employed enhanced sampling via replica permutation (rpDMD), an extension of the replica-exchange protocol with improved exchange rates and sampling efficiency.^27,28^ Our analyses reveal that the propensity to form extended PAIR interpeptide alignments during dimerization recapitulates the experimentally observed relative amyloidogenicity of the four Aβ variants. The results identify an isoform-dependent balance between β-strand preorganization and electrostatic frustration near residues 22–23 that governs productive PAIR assembly and explains the stronger amyloid-promoting effect of E22G on Aβ40 than on Aβ42. Together, these findings provide a molecular mechanism for the E22G-induced amyloidogenicity switch and support the application of monitoring PAIR alignment as a structural coordinate for early fibril-nucleating interactions.

## Results and Discussion

### Monomeric conformational ensembles of different Aβ variants

We first applied rpDMD simulations to characterize the monomer conformational dynamics of Aβ40, Aβ42, and their E22G variants. The mutation site immediately follows CHC, residues 17-21 also known as the amyloidogenic core^16,29,30^ (**Fig. 1A**). For each of the four molecular systems, twelve replicas were employed with temperatures ranging from 270 to 380 K and each replica lasted ∼1.5 μs (**Methods**). 4(**Fig. S1 and S2** in the Supplementary Information, **SI**), which suggest that all four systems reached steady states after approximately 250 ns.

**Figure 1.**
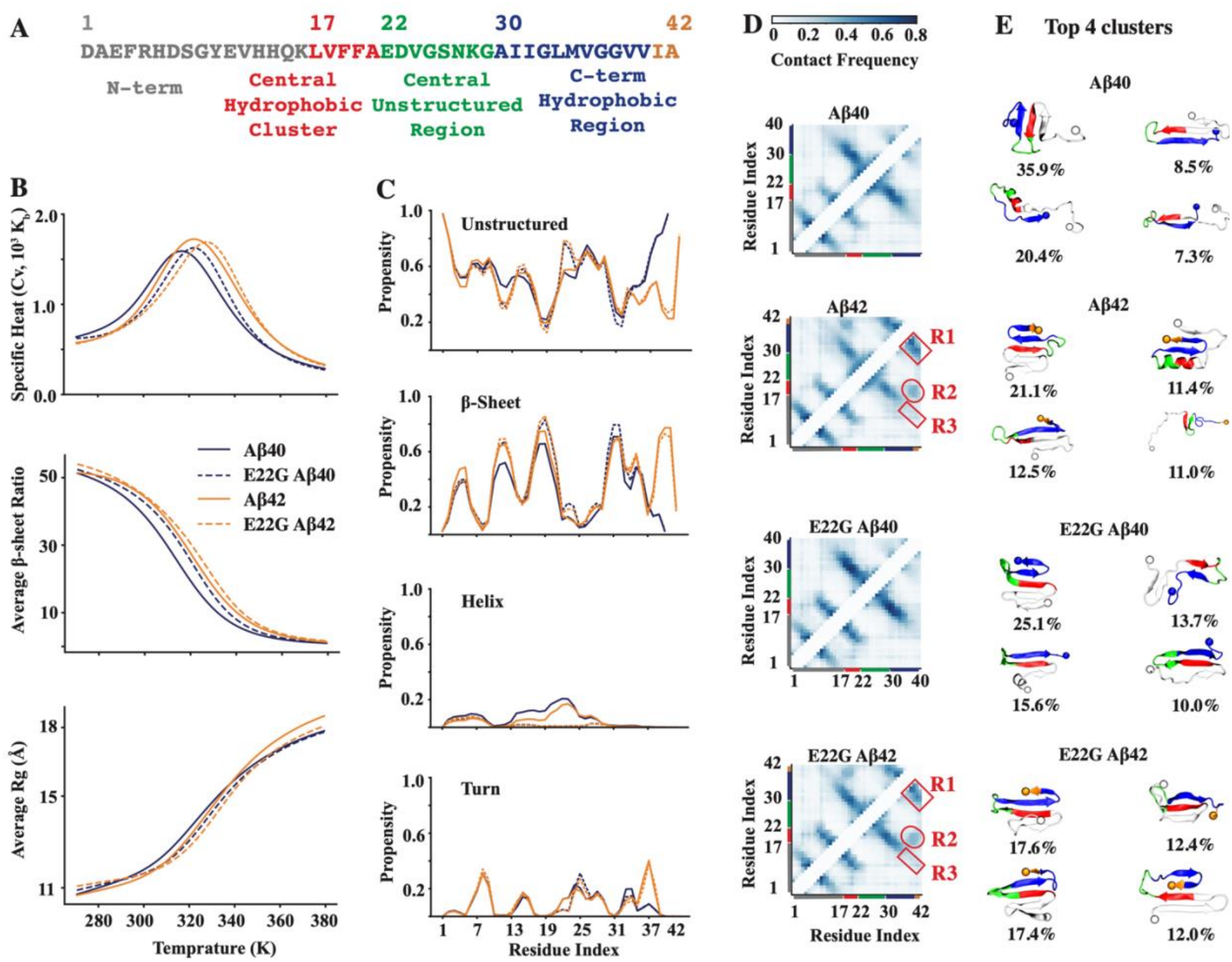
Thermodynamic and structural characterization of monomeric Aβ peptides. A) Sequence organization of Aβ peptides highlighting the N-terminal region (residues 1–16), central hydrophobic cluster (CHC; residues 17–21), central unstructured region (residues 22–29), and C-terminal hydrophobic region (residues 30–40/42). (B) Temperature-dependent properties from WHAM analysis. Top: specific heat (Cv) profiles. Middle: average β-sheet content. Bottom: radius of gyration (Rg). Aβ40 is shown in blue and Aβ42 in orange; solid lines represent wild-type peptides and dashed lines represent E22G variants. (C) Residue-wise secondary structure propensities at 310 K for unstructured, β-sheet, helix, and turn conformations. (D) Intramolecular residue–residue contact-frequency maps at 310 K. Nearest neighbor interactions along the sequence with sequence separation smaller than 4 were excluded. Red outlines labeled R1–R3 identify prominent long-range contact features in Aβ42 and E22G Aβ42. (E) Representative structures of the four most populated clusters for each peptide, with corresponding population percentages.

Using equilibrated trajectories excluding the initial 250 ns, temperature-dependent heat capacity (Cv) profiles from WHAM analysis reveal a single dominant peak in all four systems (**Fig. 1B**). The Cv peak in each system coincides with a sharp increase in radius of gyration (Rg) and a decrease in the ordered β-sheet structures (**Fig. 1B**), suggesting that the transition corresponds to the expansion from compact, partially ordered conformations toward disordered states. The melting temperature of Aβ42, denoted by the Cv peak, is higher than Aβ40, indicating a greater thermodynamic stability of Aβ42. Despite its two additional C-terminal residues, Aβ42 is more compact than Aβ40 with smaller Rg values over a wide range of temperatures until fully unfolded at high temperatures. For both isoforms, the E22G mutation increased the melting temperature with respect to their corresponding wild type. Compared with Aβ40, both Aβ42 and the E22G variants retained more β-sheet content across the whole temperature range, indicating more persistent partial ordering during thermal unfolding.

At 310 K (below their melting temperatures, **Fig. 1B**), all four peptides are predominantly unstructured in most of sequences with residual β-sheet structures (**Fig. 1C**), consistent with their intrinsically disordered nature. Dynamic β-sheet structures are found around residues 3–7 and 11–15 in the N-terminal region, 17–21 of the CHC, and 31–36 for all variants. In the 42-residue peptides, C-terminal residues around positions 39–41 exhibit high β-sheet propensity, reflecting enhanced local ordering associated with the addition of Ile41 and Ala42. This is consistent with previous NMR-guided MD studies showing distinct β-structure populations and greater C-terminal organization in Aβ,^16,31^ as well as methyl-dynamics measurements showing reduced C-terminal mobility in Aβ42.^32^ The E22G mutation mostly increased β-sheet propensities of the two β-strands around the mutation sites — i.e., CHC and residues 31-36 — in both isoforms while substantially reducing the weak helical propensity observed around residues 13–30 in the wild-type peptides, consistent with previous reports of increased β-strand propensity upon E22G substitution.^17,33^

Using the WHAM analysis, intramolecular contact frequency maps were computed at 310 K to reveal how the secondary structure preferences are organized within the monomer ensembles (**Fig. 1D**). Overall, the four peptide systems exhibited broadly similar contact patterns, dominated by short-range β-hairpin interactions, with turns centered around residues 8-9, 14-15, and 25. For both wild-type and mutant peptides, the two additional C-terminal residues in Aβ42 appeared to form multiple interactions with the rest of the peptides as highlighted in the contact maps. In addition, such interactions also seem to affect the contact frequencies among the rest of peptides. For comparison, we computed the differences in contact frequency maps between different peptide species (**Fig. S3**). Indeed, in Aβ42 peptides the interactions between CHC and the C-terminal hydrophobic region were significantly weaker than in Aβ40 (**Fig. S3A,B**). The addition of two C-terminal residues also altered the local hairpin-structures in the C-terminal by shifting the turns from around residues 33-34 to residue 37 as observed in the change of secondary structure propensities (**Fig. 1C**). The altered C-terminal organization is consistent with NMR-guided ensemble studies comparing Aβ42 and Aβ40 monmers.^16^ E22G most significantly changed local structures near the mutation sites – i.e., nearly eliminating the residual helical structures around the CHC (**Fig. S4C,D**). In addition, E22G also altered contacts across the CHC, central, and C-terminal regions in both isoforms, with the clearest increase occurring between the CHC and residues approximately 26–36 in Aβ40.

To complement the averaged contact frequencies, clustering analysis of the structural ensembles sampled around 310K (**Methods**) was performed. The obtained centroid structures and corresponding cluster sizes are shown to represent the structural ensemble – e.g., top four clusters shown in **Fig. 1E**. Additionally, binary contact maps for each of the ten centroid structures is provide in the **SI** (**Fig. S5**,**6**). The structural ensembles for all peptide systems are highly heterogeneous, featuring multiple, similarly populated clusters instead of one or few highly populated clusters. The structures are comprised of multiple local β-hairpins with residual helixes observed around CHC. For instance, the largest cluster for each of the monomer system displayed a similar multi-stranded β-sheet structure, although the exact cluster population differs from each other.

In terms of interactions involving C-terminal residues of Aβ42 (heighted in the contact maps in **Fig. 1D**), the contact probability decreases with increasing sequence separation. The local interaction of β-hairpin is readily observed in the most populated clusters of Aβ42 (**Fig. 1E**). The interaction with CHC is also present in other smaller clusters – e.g., C8 in wildtype (**Fig. S5**) and C4 in mutant (**Fig. S6**), The interaction with the N-terminus features an extended intramolecular β-sheet in which residues approximately 9–23 interact with the C-terminal segment spanning approximately residues 28–42 (e.g., C8, C9 in mutant Aβ42 (**Fig. S6**).

Together, our systematic computational analysis revealed that Aβ monomers form highly dynamic and heterogenous structural ensembles with significant β-sheet propensities at 310 K. The addition of C-terminal residues in Aβ42s as well as E22G mutations perturb both structures and dynamics of the ensembles. To uncover how these changes impact amyloid aggregation, we next study dimerization dynamics of all four peptides.

### Dimerization thermodynamics of different Aβ variants

We performed dimerization simulations of all four Aβ variants using rpDMD, with 13 replicas for molecular systems and each replica also lasted for 1.5 μs. Equilibration was assessed from the convergence of the time evolution of the potential energy, number of interchain hydrogen bonds, and replica-averaged secondary-structure populations (**Fig. S7-S9**) suggesting that the simulation reached steady states after approximately 250 ns. Hence, the initial 250 ns were therefore excluded from the equilibrium and thermodynamics analyses. For each of the four dimer systems, the C_v_ profile as the function of simulation temperature features a major peak that corresponds to dimer dissociation with the loss of inter-molecular hydrogen bonds and a β-sheet-to-coil transition (**Fig. 2A**). For all four Aβ variants, the dimer dissociation temperatures are higher than the corresponding monomer melting temperatures, and the dimers have higher β-sheet contents than isolated monomers (**Fig. 1A**), suggesting that intermolecular interactions upon dimerization stabilize the composite monomers. As in monomer simulations, E22G mutation stabilizes the dimer for both Aβ40 and Aβ42, while the longer Aβ variants are overall more stable than the shorter ones. Specifically, the dimer stability follows the increasing order of WT Aβ40 < E22G Aβ40 < WT Aβ42 < E22G Aβ42. Hence, thermal stability of both monomers and dimers alone cannot recapitulate the sequence-dependent amyloidogenicity as observed in experiments,^23^ and thus, further analyses and investigations are needed.

**Figure 2.**
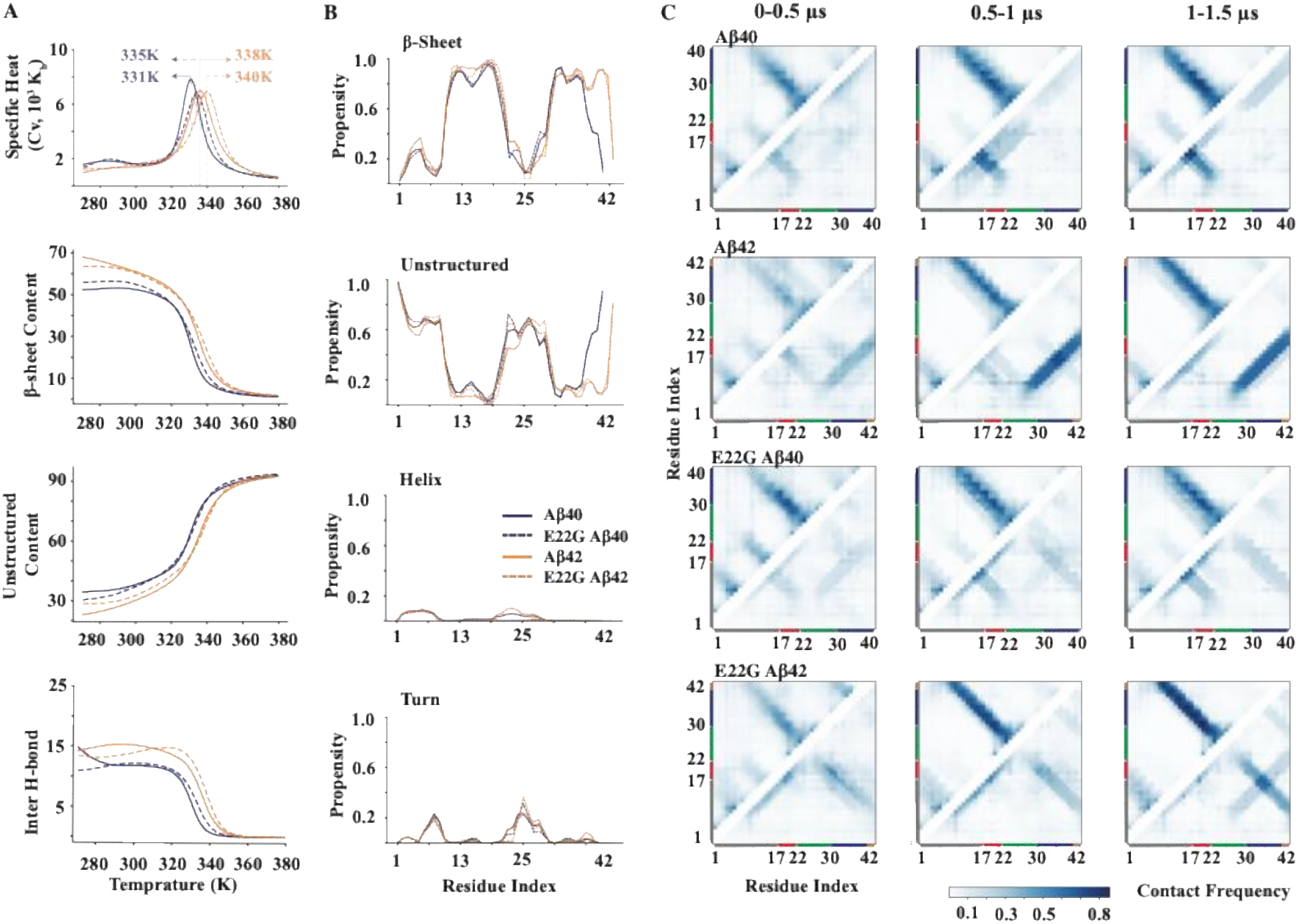
Thermodynamic properties and contact organization across successive sampling windows of Aβ dimers. (A) Temperature-dependent specific heat (C_v_), average β-sheet ratio, average unstructured ratio, and number of interchain hydrogen bonds for Aβ40, Aβ42, E22G Aβ40, and E22G Aβ42 dimers obtained from WHAM analysis of the equilibrated trajectories. Vertical lines in the C_v_ plot indicate the melting temperatures determined from the C_v_ maxima: 331 K for Aβ40, 335 K for E22G Aβ40, 338 K for Aβ42, and 340 K for E22G Aβ42. (B) Residue-wise β-sheet, unstructured, helix, and turn propensities at 310 K. (C) Intra- and interchain residue–residue contact-frequency maps calculated over three consecutive sampling windows (0–0.5, 0.5–1.0, and 1.0–1.5 μs) of the full rpDMD trajectories. The upper and lower triangles represent intra- and interchain contacts, respectively, and color intensity indicates contact frequency. The full 1.5 μs trajectories are shown in panel C to compare contact organization across sampling windows, whereas equilibrium analyses in panels A and B were performed after excluding the initial 250 ns of each replica. Sequence-region bars indicate the N-terminal region (gray), central hydrophobic cluster (CHC; red), central region (green), and C-terminal hydrophobic region (blue); Ile41 and Ala42 in Aβ42 are indicated in orange.

We next computed the secondary structure propensities per residue for each of four dimer system at 310 K (**Fig. 2B**). Compared to isolated monomers (**Fig. 1C**), the β-sheet propensities for the first β-strand of residues 1-7 decrease, but the rest of remaining β-strands increase upon dimerization. In particular, β-strands 2 and 3 in isolated monomers prefer to be extended into a single strand in dimers with hairpin-turn propensity around residue 15 reduced. The β-strand after the long loop of residues 23-29 also becomes longer, especially in the 42-residue variants where the hairpin-turn propensity around residue 37 significantly deceases.

To determine how intermolecular interactions of different Aβ variants contribute to the secondary structural changes upon dimerization, we further computed the residue-wise contact frequency maps intra and inter peptides to respectively quantify tertiary and quaternary structures (**Methods**). In molecular relaxation from “off equilibrium”, different parameters can have different relaxation times (e.g., **Fig. S1,2 and Fig. S7-S9**). To evaluate the sampling convergence of these high-dimensional parameters in our rpDMD simulations, the 1.5 μs per replica trajectories were partitioned into three consecutive 0.5-μs sliding windows to compute the contact frequency map at 310K using WHAM (**Fig. 2C**). Since the dimer simulations started with two isolated monomers, the intramolecular contact frequencies (upper diagonal plots in **Fig. 2C**) in the first 0.5 μs resemble those observed in monomer simulations (**Fig. 1D**). Accordingly, the interpeptide contact frequences (lower diagonal plots in **Fig. 2C)** in the first 0.5-μs window are also weaker than those at later simulation times. As the simulation time increases, both intra- and interpeptide contact frequencies start to converge in all four systems. Specifically, the equilibrated intrapeptide contacts in all four systems are dominated by a long hairpin centered around residues 23-29, consistent with the observed changes in secondary structures (**Fig. 2B**). Interpeptide contacts, on the other hand, have larger differences across different Aβ variants. Next, these structural differences are examined in greater detail using the last 0.5-μs simulations below.

### Comparison of structural elements in dimers between different Aβ variants

Based on the final 0.5 μs of each trajectory, we examined representative dimer structures with inter- or intra-molecular interactions corresponding to the major patterns in the contact frequency maps at 310K for both wild-type peptides (**Fig. 3)** and E22G mutants (**Fig. 4**). Compared to isolated monomers (upper diagonals of contact maps in **Fig. 1D**), all four peptides underwent similar conformational changes upon dimerization, albert with subtle differences (upper diagonals of contact maps in **Figs. 3&4**). Specifically, the second β-hairpin observed in isolated monomers with its turn around residues 14-15 was significantly weakened upon dimerization, particularly in Aβ42 peptides where the corresponding interaction pattern nearly disappeared (**Fig. 3B** and **Fig. 4B**). The C-terminal β-hairpin in Aβ42 monomers with its turn around residue 37 was also substantially weakened with near zero contact frequencies in dimers. The third β-hairpin centered around residues 25-28, on the other hand, became longer by extending till the end of C-terminus and incorporating additional residues towards the N-terminus into the paired β-strands. In Aβ40s (**Fig. 3A** and **Fig. 4A**), however, formation of this extended β-hairpin required the unfolding of the second β-hairpin centered around residues 14-15. This structural competition resulted in the co-existence of shorter and longer β-hairpin conformations. Interestingly such structural competition was not observed in Aβ42 peptides, likely because the two additional C-terminal hydrophobic residues stabilize the longer β-hairpin, although similar conformation was only weakly populated in isolated monomers (e.g., interaction R3 in **Fig. 1D**).

**Figure 3.**
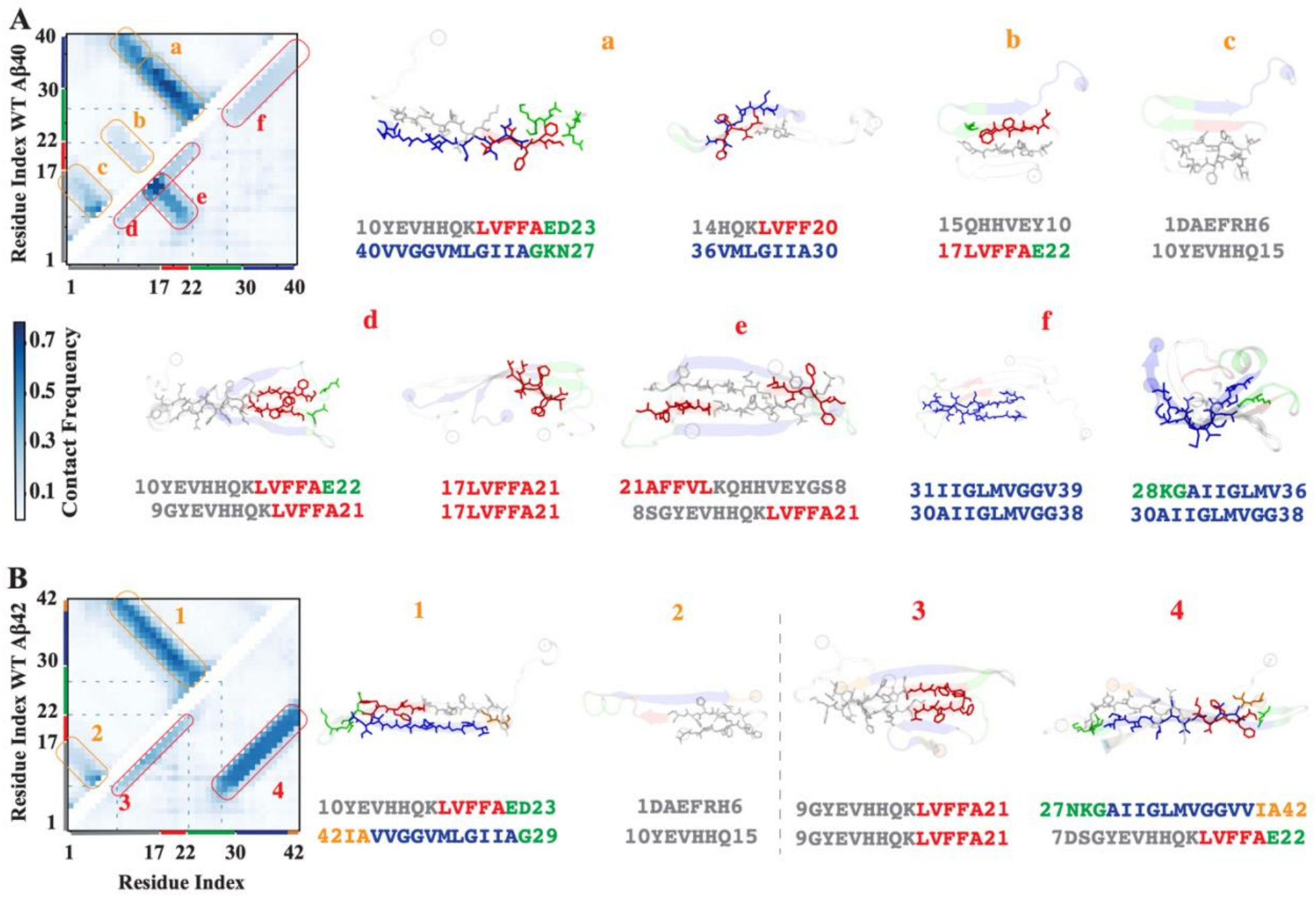
Equilibrium intra- and interchain contact modes of WT Aβ40 and WT Aβ42 dimers. Ensemble-averaged residue–residue contact-frequency maps and representative structures of the major contact regions for (A) WT Aβ40 and (B) WT Aβ42 at 310 K, calculated from the final 0.5 μs trajectories. The lower and upper triangles show interchain and intrachain contacts, respectively, and color intensity indicates contact frequency. Red and orange outlines mark the selected interchain and intrachain contact regions, respectively. Representative structures corresponding to each labeled contact region are shown with the interacting residues as sticks, and the sequences below indicate the interacting residues and their relative orientation. Residues are colored by sequence region: N-terminal (gray), CHC (red), central region (green), and C-terminal hydrophobic region (blue), with Ile41 and Ala42 in Aβ42 shown in orange.

**Figure 4.**
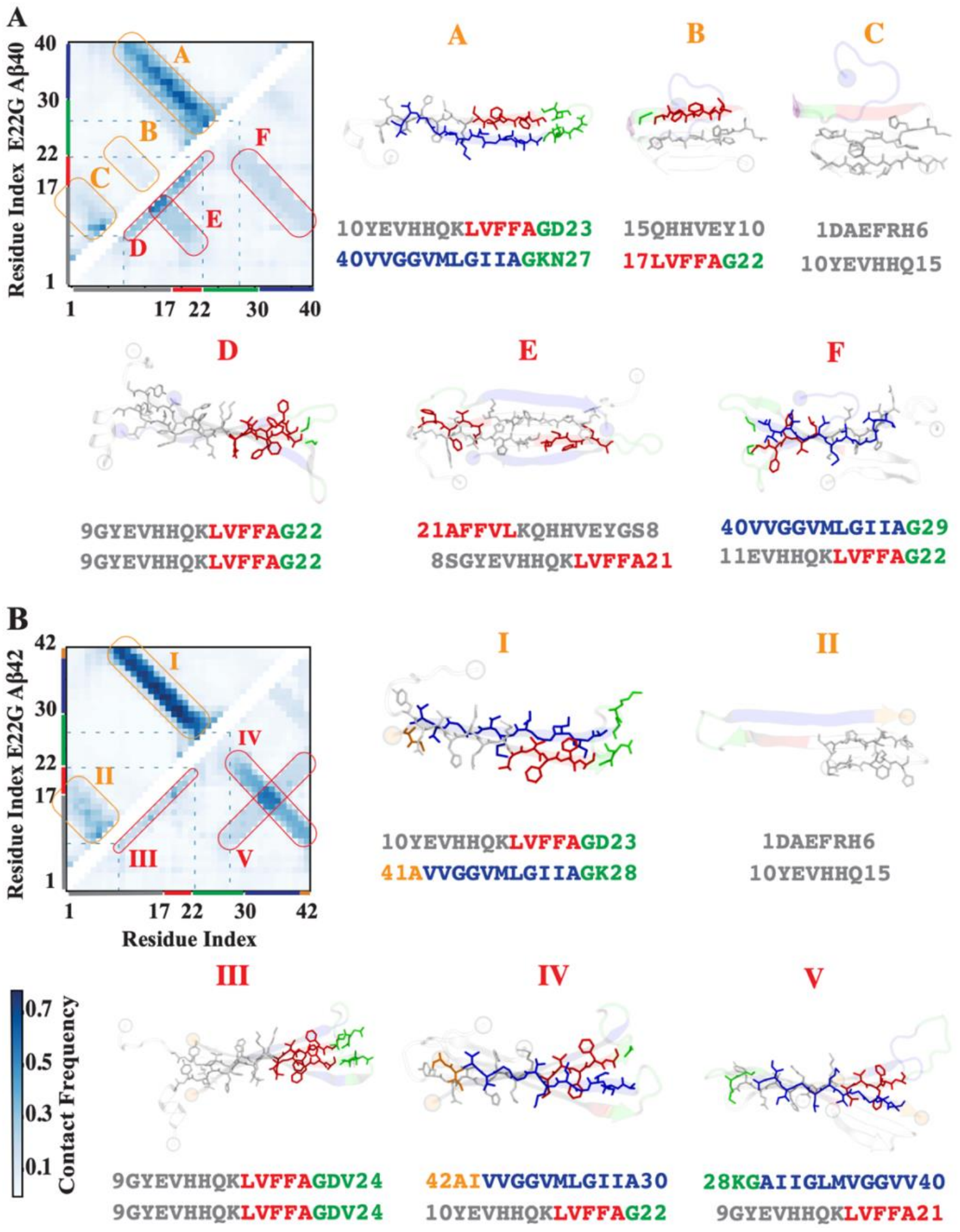
Equilibrium intra- and interchain contact modes of E22G Aβ40 and E22G Aβ42 dimers. Ensemble-averaged residue–residue contact-frequency maps and representative structures of major contact regions for (A) E22G Aβ40 and (B) E22G Aβ42 at 310 K, calculated from the equilibrated 0.5 μs trajectories. The lower and upper triangles show interchain and intrachain contacts, respectively, and color intensity indicates contact frequency. Red and orange outlines mark the selected interchain and intrachain contact regions, respectively. Representative structures corresponding to each labeled contact region are shown with the interacting residues as sticks, and the sequences below indicate the interacting residues and their relative orientation. Residues are colored by sequence region: N-terminal (gray), CHC (red), central region (green), and C-terminal hydrophobic region (blue), with Ile41 and Ala42 in Aβ42 shown in orange.

Regarding intermolecular interactions (the lower diagonals of contact maps in **Fig. 3&4**), the major contact patterns for all four Aβ variants could be divided into two distinct regions – the first spanning residues ∼9-22 and the second extending approximately from residue 28 to the C-terminus. This separation likely arises from the propensity of individual peptides to form long β-hairpins with turns around residues 25-28, such that favorable intermolecular interactions are primarily mediated by the two corresponding β-strands of these hairpins. Despite this common division of contact regions, substantial variations in intermolecular interaction patterns were observed among the different Aβ variants. In WT Aβ40, there are three major contact patterns (**Fig. 3A**), including two near or along the diagonal corresponding to parallel intermolecular β-sheets formed between the respective contact regions of the two peptides, and one perpendicular to the diagonal indicative of an antiparallel β-sheet formed between the first contact region (i.e., residues 9-22) of the two peptides. Typically, intermolecular contacts along the diagonals of the contact maps indicate PAIR alignment. Here, however, the two contact patterns near or along the diagonal were relatively broad, particularly for the second contact region, suggesting the presence of parallel off-register alignment in the dimer ensemble (e.g., the corresponding snapshots in **Fig. 3A**). In WT Aβ42, intermolecular contact patterns were dominated by two parallel alignment modes – one involving the first contact regions of both peptides (pattern 3 in **Fig. 3B**), and the other involving the first contact region of one peptide and the second contact region of the other peptide (pattern 4 in **Fig. 3B**). Compared with WT Aβ40, the contact pattern along the diagonal exhibited higher contact frequencies, with stronger contacts concentrated closer to the diagonal, consistent with a greater propensity for PAIR alignment in WT Aβ42 dimer ensemble.

For the E22G Aβ40 mutant (**Fig. 4A**), PAIR alignment in the first contact region was significantly enhanced, as evidenced by increased frequencies along the diagonal compared with WT Aβ40 (**Fig. 3A**), whereas antiparallel align between the same regions of the two peptides was weakened. The near-diagonal contact pattern observed in the second contact region of WT Aβ40 disappeared and was replaced by an antiparallel alignment between the first contact region of one peptide and the second contact region of the other peptide. In the E22G Aβ42 mutant (**Fig. 4B**), off-register parallel alignments in the first contact region were reduced, as indicated by narrower contact patterns concentrated closer to the diagonal compared with WT Aβ42 (**Fig. 3B**). Parallel alignments between the first contact region of one peptide and the second contact region of the other peptide were weakened, whereas antiparallel alignments between these regions were enhanced, similar the changes observed in E22G Aβ40. This shift towards antiparallel alignment is driven by reduced electrostatic repulsion, as these arrangements bring residues 22-23 of the two peptide chains into proximity (e.g., snapshots C in **Fig. 4A**, and IV in **Fig.4B**). Residue 22-centered contact analysis further showed that E22G reorganizes the surrounding intermolecular interface in an isoform-dependent manner (Fig. S9). In WT Aβ40, E22 interacts mainly with the central region of the partner peptide, whereas in WT Aβ42 it also forms prominent contacts with the extended C-terminal region, including Ile41 and Ala42. E22G shifts residue-22 contacts toward the central interface, particularly residues 20–23, while E22G Aβ42 retains both central and downstream contacts. The increased involvement of the Gly22/Phe20 region is consistent with the reported intramolecular Gly22–Phe20 NH–π interaction in monomeric E22G Aβ40.^25^

Taken together, our structural analysis of the dimer systems suggests that the propensity to form PAIR alignments, which represent fibril-like structural elements, may recapitulate the relative amyloidogenicity of different Aβ variants. Next, we quantify PAIR alignment propensity of each Aβ variant and assess the effects of peptide length and the E22G mutation.

### PAIR contact propensity recapitulates the variant-dependent amyloidogenicity

For each dimer, we calculated the number of residues participating in PAIR alignments (N_PAIR_).^34^ To avoid overcounting parallel β-sheets with one- or two-residue shifts, we defined PAIR contacts between same residues of two peptide chains using a cutoff distance of 0.6 nm between side-chain heavy atoms. For glycine, the Cα atom was used with a cutoff distance of 0.5 nm. A PAIR alignment was required to contain at least two consecutive PAIR contacts along the peptide sequence. Using WHAM analysis, we computed the probability distribution of N_PAIR_ at 310 K, and subsequently calculated the complementary cumulative probability distribution function, defined as the probability of forming at least a given number of PAIR contacts, to better illustrate the differences in PAIR β-sheet formation propensity among the four Aβ variants (**Fig. 5A and B, respectively**).

**Figure 5.**
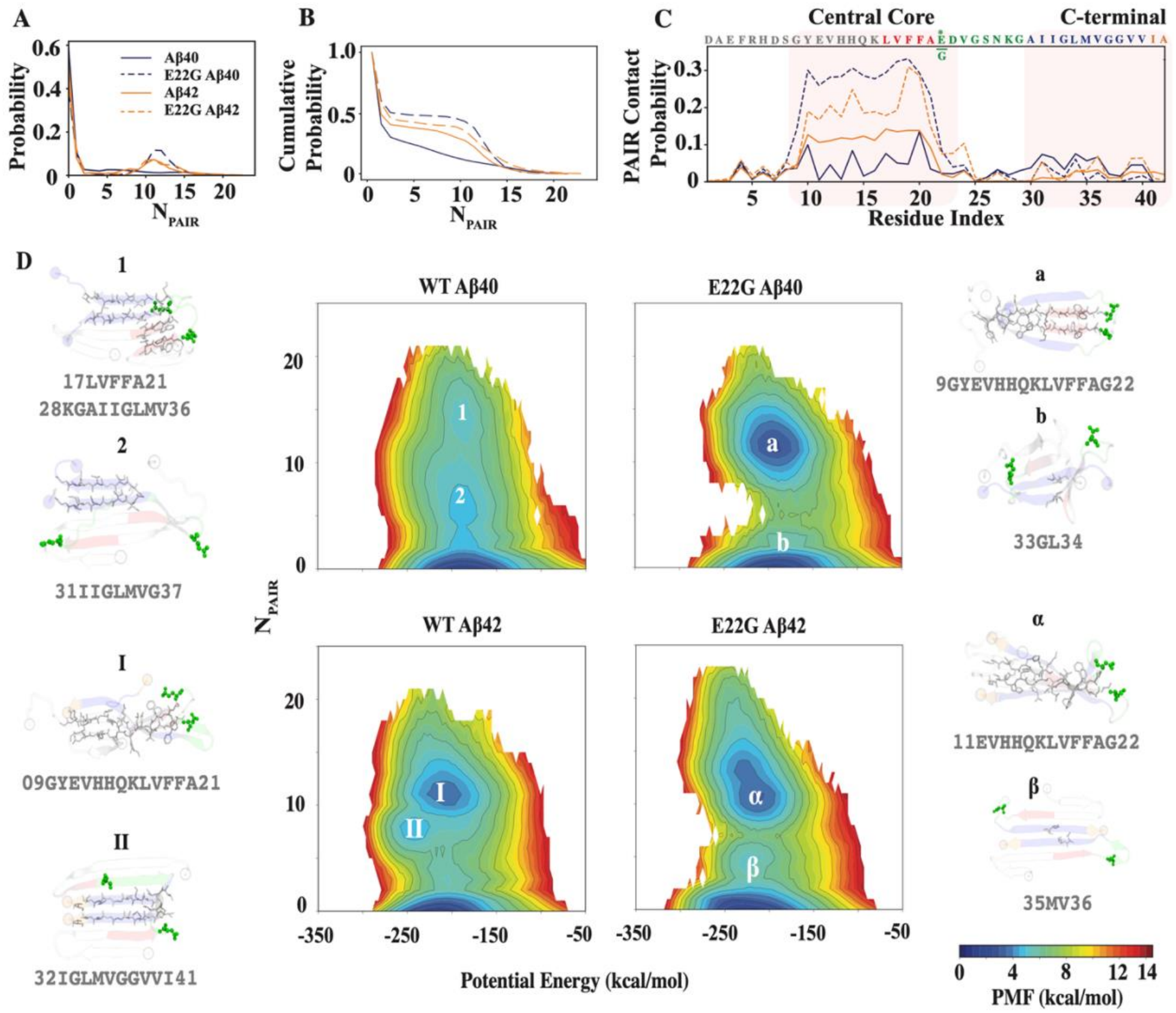
PAIR-contact propensity and free-energy organization of fibril-like dimer states at 310 K. (A) Probability distributions of the number of parallel in-register interchain contacts (NPAIR) for WT Aβ40, E22G Aβ40, WT Aβ42, and E22G Aβ42 dimers. (B) Complementary cumulative probability distribution of N_PAIR_, representing the probability of forming at least the indicated number of PAIR contacts. Higher N_PAIR_ values indicate a greater extent of fibril-like alignment between the two chains. (C) Residue-wise probability of PAIR-contact formation. (D) Potential of mean force (PMF) projected onto total potential energy and N_PAIR_. Representative conformations were selected from the indicated free-energy basins by matching the potential energy and N_PAIR_ ranges of the corresponding basins. Interfacial residues are shown as gray sticks, while E22 in the WT systems and D23 in the E22G systems are highlighted as green spheres to indicate the locations of acidic residues near the mutation site. The PMF is reported in kcal/mol.

The probability distributions of N_PAIR_ exhibited a dominant peak at zero for all four Aβ variants, indicating that a substantial fraction of the dimer ensemble did not form PAIR contacts (**Fig. 5A**). In addition, E22G Aβ40 and both Aβ42 variants exhibited a second peak around 10–12 PAIR contacts, with the highest peak observed for E22G Aβ40. The complementary cumulative probability distributions further showed that E22G Aβ40 exhibited the highest probability of forming PAIR alignments, particularly those involving approximately 10–12 in dimerization, whereas WT Aβ40 showed the lowest propensity to form PAIR alignment (**Fig. 5B**). Residue-wise PAIR contact probability (**Fig. 5C**) further revealed that PAIR alignments preferentially involved residues 10-21, corresponding to the first contact regions in **Figs. 3** and **4**. WT Aβ42 exhibited a greater PAIR propensity than WT Aβ40, but the E22G mutation produced a much smaller enhancement in Aβ42 as in Aβ40. Overall, these results suggest that the PAIR propensity derived from our rpDMD dimerization simulations correlates with the relative amyloidogenicity of the four Aβ variants.

Residue-wise PAIR-contact probabilities also showed that the effect of E22G extended beyond the mutation site **(Fig. 5C)**. In both isoforms, the mutation increased PAIR-contact probabilities across residues approximately 10–21, with a more pronounced enhancement in Aβ40. Thus, although the mutation occurs at position 22, its effect on PAIR alignment extends across a broader segment encompassing the CHC and adjacent N-terminal residues. To further characterize the thermodynamic properties of the dimer ensembles, we computed the potential of mean force (PMF) as a function of total potential energy and N_PAIR_ at 310 K **(Fig. 5D)**. All four variants exhibited a low-free-energy region at N_PAIR_ = 0. A second low-free-energy region involving approximately 10–12 PAIR contacts was observed for E22G Aβ40 and both Aβ42 variants, whereas the corresponding region in WT Aβ40 had a higher free energy. Among the four variants, E22G Aβ40 exhibited the lowest relative free energy in this higher-N_PAIR_ region. Aβ42 variants also exhibited lower relative free energies in this region than WT Aβ40, indicating greater thermodynamic accessibility of extended PAIR alignments. At higher N_PAIR_, the PMF landscapes of both E22G variants extended toward lower potential energies, a trend also observed in WT Aβ42. This shift suggests that more extensive PAIR alignments can be associated with energetically favorable configurations. Together, these results are consistent with the variant-dependent PAIR propensities observed in **Fig. 5A, B and C**.

Representative structures selected from the labeled regions of the PMF landscapes illustrate how PAIR alignment affects the spatial arrangement of negatively charged residues near the mutation site **(Fig. 5D)**. In the selected low-N_PAIR_ structures of WT Aβ40 and Aβ42, the two E22 residues are spatially separated, whereas they are brought into closer proximity in the extended PAIR-aligned structures. In the E22G variants, D23 remains a negatively charged residue immediately adjacent to the mutation site. The two D23 residues are separated in the selected low-N_PAIR_ structures but are brought closer together in the higher-N_PAIR_ structures. Thus, although E22G removes one source of electrostatic frustration, the proximity of D23 residues suggests that extended PAIR alignment may still incur an electrostatic penalty. The effect of this electrostatic frustration on PAIR assembly likely depends on the stabilizing interactions formed between the aligned peptides. In WT Aβ42, the extended β-strand spanning the CHC and adjacent residues can form backbone hydrogen bonds and hydrophobic contacts upon PAIR alignment, potentially compensating for unfavorable interactions between charged residues near positions 22–23. In contrast, the shorter β-strands formed around the CHC in WT Aβ40 may provide fewer stabilizing interactions, making electrostatic frustration a greater barrier to extended PAIR alignment. Removal of the E22 charge by the Arctic mutation may therefore have a stronger effect on PAIR formation in Aβ40 than in Aβ42, consistent with the experimentally observed shift in amyloidogenicity toward E22G Aβ40.^23^

### Sequence-dependent determinants of PAIR alignment and the Aβ40/Aβ42 amyloidogenicity switch

Our results suggest that the amyloidogenicity of the four Aβ variants depends not only on their tendency to associate, but also on the structural organization of the associated peptides. All four variants formed stable dimers, but their propensities to form extended PAIR alignments differed substantially. This distinction was most evident for the E22G variants: E22G Aβ42 formed the most thermally stable dimer, whereas E22G Aβ40 showed the highest probability of forming alignments containing approximately 10–12 PAIR contacts. Thus, global dimer stability and fibril-compatible intermolecular organization represent different properties. The PAIR propensity, rather than thermal stability alone, reproduces both the greater amyloidogenicity of WT Aβ42 relative to WT Aβ40 and its reversal toward E22G Aβ40 **(Figs. 2 and 5)**, consistent with experimental observations.^23^

The different PAIR propensities can be understood from the balance between the stabilizing interactions formed upon alignment and electrostatic frustration near residues 22–23. In Aβ42, interactions involving Ile41 and Ala42 promote an extended β-hairpin centered around residues 25–28 and a longer β-strand spanning the CHC and adjacent N-terminal sequence. When two such segments form a PAIR interface, the longer aligned region can generate additional backbone hydrogen bonds and hydrophobic contacts. These favorable interactions can compensate for the electrostatic penalty associated with bringing E22 and D23 from the two chains into proximity. In Aβ40, the corresponding central region more frequently forms shorter β-strands and competing hairpin structures. Alternative off-register parallel and antiparallel arrangements further compete with productive PAIR assembly **(Figs. 3 and 4)**. Consequently, Aβ40 gains fewer stabilizing interactions from extended alignment, making electrostatic frustration a greater barrier.

This model also explains why E22G produces a stronger effect in Aβ40. Removal of the negatively charged Glu22 side chain reduces the electrostatic penalty associated with PAIR formation in both isoforms. However, WT Aβ42 can partly overcome this penalty through the greater number of favorable interactions formed by its longer, preorganized central β-strand. WT Aβ40 has fewer compensating interactions and therefore benefits more strongly from removal of the E22 charge. D23 remains negatively charged after the mutation and may continue to oppose alignment, so E22G reduces rather than eliminates electrostatic frustration. In addition, the effect of E22G is not confined to residue 22. The mutation increases PAIR-contact probabilities throughout residues approximately 10–21, indicating that it reorganizes a broader central intermolecular interface **(Fig. 5)**. This broader effect is consistent with the proposed role of E22 in regulating access to the adjacent hydrophobic region^22^ and with the reported Gly22–Phe20 NH–π interaction in monomeric E22G Aβ40.^25^

The proposed mechanism connects conformational organization before association with the structure of the resulting intermolecular interface. The Aβ42 C-terminal extension alters contacts throughout the monomer and increases the accessibility of a central conformation that can form an extended PAIR interface during dimerization **(Fig. 1)**. Earlier DMD simulations of WT and E22G Aβ40 and Aβ42 oligomerization similarly found that Aβ42 assembly was dominated by C-terminal interactions, whereas Aβ40 oligomerization depended more strongly on interactions within the central hydrophobic region.^35^ This interpretation is consistent with the strong sensitivity of Aβ42 nucleation to its extreme C-terminal region^18^ and with the N* framework, in which aggregation propensity depends on the accessibility of assembly-competent conformations within the monomer ensemble.^36^ Our results extend these observations by showing how isoform-dependent conformational organization promotes the formation of extended PAIR contacts during dimerization.

All-atom Monte Carlo simulations of Aβ42 variants showed that mutation-dependent conformational differences were concentrated within residues 20–30 and that turn formation around residues 25–30 increased upon dimerization.^37^ The structural survey of deposited Aβ42 fibrils further supports the relevance of the central PAIR interface. Despite differences in their overall morphologies, many fibril structures contain an extended backbone segment within residues 11–21, followed frequently by a turn or loop-like region within residues 22–29 **(Figs. 6 and S10).** Consistent with this structural survey, residue-by-residue spin-label EPR analysis identified residues 21–30 as a partly ordered loop.^38^ Although the precise local geometry varies among fibril polymorphs, these complementary observations show that the central PAIR-forming segment and the following loop are recurrent features of Aβ42 fibril organization. This correspondence provides a structural connection between the intermolecular organization sampled during early association and the parallel in-register architecture of mature amyloid fibrils.

**Figure 6.**
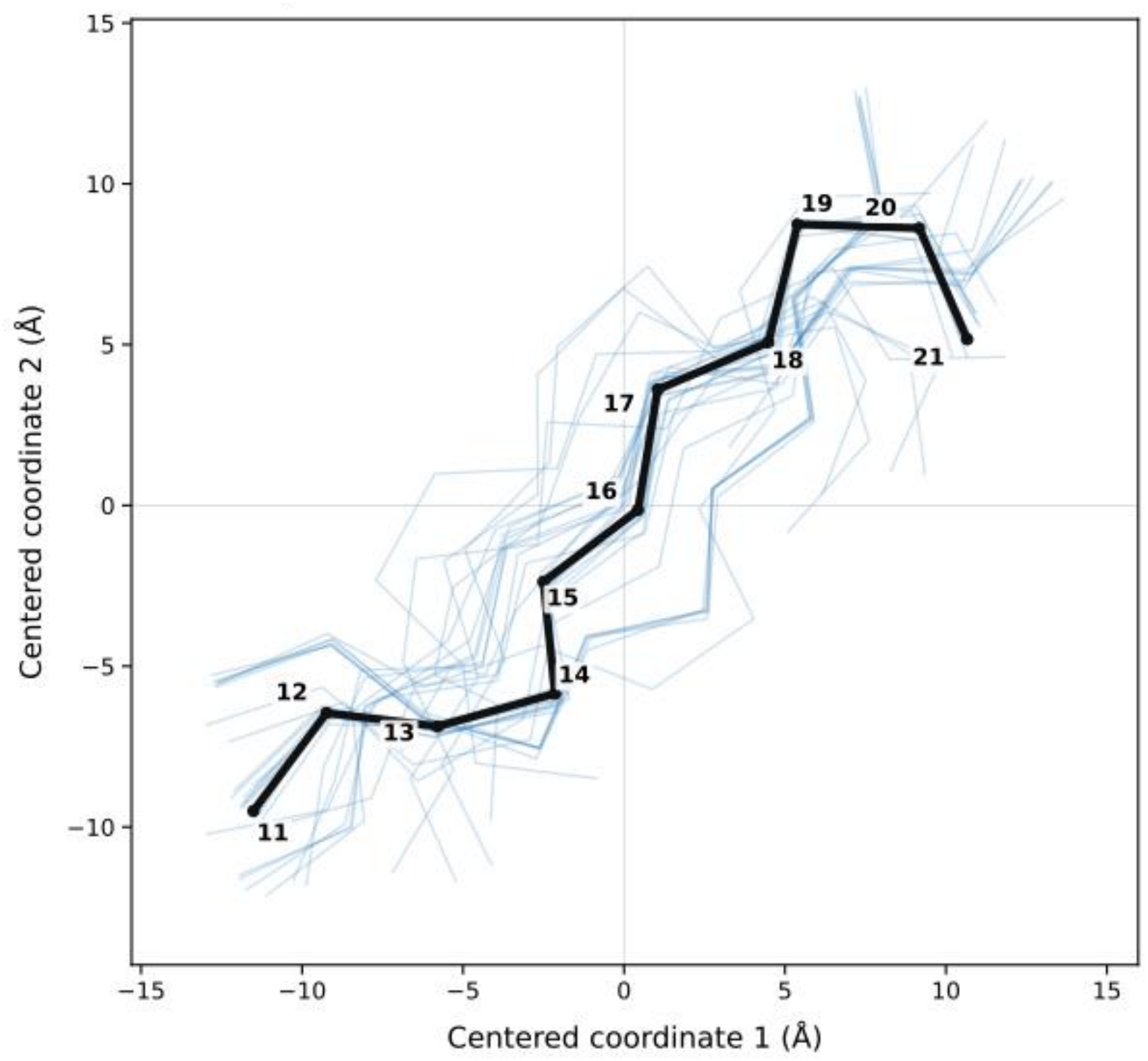
Local structural superposition of the central segment across deposited Aβ42 fibril structures. Thirty-six experimentally determined Aβ42-related fibril models with complete Cα coordinates for residues 11–21 were superposed onto the medoid structure, PDB 8KF4, by a least-squares Kabsch fit using only this segment. Thin blue traces represent the aligned fibril structures, and the black trace represents the medoid. Residue positions are labeled along the medoid trace. The axes show Cartesian coordinates centered on the centroid of the 8KF4 reference segment.

## Conclusion

Our simulations reveal that the Arctic amyloidogenicity switch is governed by an isoform-dependent balance between β-strand preorganization and electrostatic frustration. Interactions involving Ile41 and Ala42 promote formation of a longer central β-strand in Aβ42, which can form additional backbone hydrogen bonds and hydrophobic contacts upon PAIR alignment. These favorable interactions compensate for unfavorable electrostatic interactions near E22–D23. In contrast, Aβ40 forms shorter β-strands and more heterogeneous intermolecular interfaces, making electrostatic frustration a greater barrier to PAIR assembly and removal of the E22 charge correspondingly more effective. Thus, the Aβ42 C-terminal extension and E22G enhance fibril-compatible assembly through complementary mechanisms: the former increases the stabilization gained upon alignment, whereas the latter decreases its electrostatic cost. This balance explains the different responses of Aβ40 and Aβ42 and identifies PAIR formation as a sequence-sensitive structural coordinate of early Aβ assembly.

In summary, our results provide a structural explanation for two linked features of Aβ amyloidogenicity: the greater aggregation propensity of WT Aβ42 relative to WT Aβ40 and its reversal by the Arctic E22G mutation. Ile41 and Ala42 promote extended central–C-terminal organization across the Aβ42 monomer and dimer ensembles and increase access to fibril-compatible PAIR-rich states. E22G acts through a distinct route, broadly enhancing central PAIR organization, with the largest changes occurring across residues approximately 9–21 and a particularly strong effect in Aβ40. Global dimer stability and association alone do not reproduce these sequence-dependent behaviors. Instead, the two sequence perturbations converge on enhanced accessibility of PAIR-aligned intermolecular states, linking sequence-dependent conformational organization to the Aβ40/Aβ42 amyloidogenicity switch.

## Methods

### Discrete molecular dynamics simulations with replica-permutation enhanced sampling

All simulations were performed using the all-atom discrete molecular dynamics (DMD) algorithm within the Medusa force field framework. DMD represents interatomic interactions as discretized stepwise potentials rather than continuous functions, enabling efficient sampling of conformational space over extended timescales. The Medusa force field has been benchmarked for protein folding, protein-ligand binding, protein-nanoparticle/molecule interactions, and polynucleotide and RNA structure prediction.^26,39–42^ Simulations employed an all-atom protein representation with the EEF1 implicit solvent model.^43^ The potential energy function included bonded interactions (covalent bonds, bond angles, and dihedrals) and non-bonded interactions (van der Waals solvation, hydrogen bonding, and electrostatics). Hydrogen bonds were modeled using a reaction-like algorithm^26,44^ while electrostatic interactions were treated using a screened Debye–Hückel approximation with a Debye length of 10 Å. Temperature was maintained using the Andersen thermostat. Replica-permutation attempts were performed every 10 ps. The DMD software is available through Molecules In Action, LLC (www.moleculesinaction.com).

To enhance conformational sampling, replica-permutation discrete molecular dynamics was applied. The replica-permutation protocol^27,28^ is an extension of the widely used replica-exchange enhanced sampling. In replica-exchange simulations, multiple replicas at different temperatures are simulated in parallel. Exchange attempts between neighboring temperature replicas occur at regular intervals, and configurations are swapped with a probability given by the Metropolis criterion.^45^ This allows the system to escape local energy minima. Unlike pairwise exchange, rpDMD permutes temperatures among more than two replicas simultaneously using the Suwa-Todo algorithm,^46^ which minimizes the rejection ratio. Replicas were grouped into consecutive sets of four, and temperatures within each group were permuted periodically, enabling efficient escape from local energy minima. This approach is particularly advantageous for dimer systems, where the rugged free energy landscape and slow interchain reorientation would otherwise lead to frequent exchange rejections under conventional replica-exchange protocol.

### Molecular systems

To investigate how sequence variation and mutation influence early-stage Aβ aggregation, we studied four Aβ peptide systems: wild-type Aβ40, wild-type Aβ42, and their Arctic variants E22G Aβ40 and E22G Aβ42. The wild-type sequences correspond to residues 1–40 and 1–42 of the Aβ peptide. The Arctic variants carry the E22G substitution (Glu22 → Gly). The sequence organization and residue partitioning are shown in Fig. 1A. Monomer simulations were initiated from representative peptide structures extracted from experimentally determined fibrillar configurations: PDB: 5KK3 for Aβ42,^47^ 2LMP for Aβ40,^48^ 8J47 for E22G Aβ40^23^ and 8BFZ for E22G Aβ42.^24^ Prior to simulation, each structure was subjected to structural relaxation, yielding extended, coil-like conformations with minimal residual fibril contacts. Although fibril-derived structures were used as initial configurations, the broad temperature range (270–380 K), extended per-replica sampling (1.5 μs), and convergence of the averaged potential energy and secondary-structure populations after approximately 250 ns support equilibration of the sampled ensembles (Figs. S1–S2). Dimer simulations were initiated by randomly placing two independently relaxed monomers within the same simulation box with a minimum interchain separation of 1.5 nm, ensuring unbiased sampling of association events without any pre-imposed intermolecular contacts.

Monomer simulations used 12 replicas spanning a temperature range of 270–380 K. The dimer temperature ladder comprised 12 replicas for Aβ40 systems and 13 replicas for Aβ42 systems over the same overall temperature range. The additional replica for 42-residue systems in dimer simulations was included to maintain comparable exchange probabilities across the temperature range given the larger conformational space of the longer peptide. All simulations were performed in a 15 nm cubic simulation box, providing sufficient space for peptide conformational sampling and dimer association. The dimer systems were compared under identical finite-volume conditions; the end-to-end distance of fully extended peptide conformations remains well below the box dimensions under all sampled conditions. Each replica was simulated for 1.5 μs, yielding total sampling times of 18 μs for each monomer system and each Aβ40 dimer systems and 19.5 μs for Aβ42 dimer systems. Detailed simulation parameters are summarized in Table 1.

**Table 1.** Simulation parameters.

| **System** | **Replicas** | **Total time (μs)** |
|---|---|---|
| **Monomer (15 nm box, 1.5 μs per replica)** |  |  |
| Aβ40 | 12 | 18.0 |
| E22G Aβ40 | 12 | 18.0 |
| Aβ42 | 12 | 18.0 |
| E22G Aβ42 | 12 | 18.0 |
| **Dimer (15 nm box, 1.5 μs per replica, 2 peptides)** |  |  |
| Aβ40 | 12 | 18.0 |
| E22G Aβ40 | 12 | 18.0 |
| Aβ42 | 13 | 19.5 |
| E22G Aβ42 | 13 | 19.5 |

### Weighted histogram analysis method

Data collected from the rpDMD simulations were analyzed using the weighted histogram analysis method (WHAM)^49^ to reconstruct the potential of mean force (PMF) and other thermodynamic properties. The principal objective of WHAM is to estimate the density of states, ρ(E), by self-consistently combining histograms from multiple simulation trajectories.^49^ From ρ(E), the partition function Z(T) at any temperature T is calculated as:

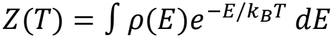

The probability P(A) of observing a specific structural parameter A (such as β-sheet content, radius of gyration, or number of contacts) was determined by:

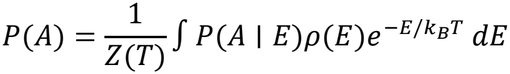

where P(A|E) represents the conditional probability of observing A within the energy interval (E, E + dE) across all sampled trajectories. The PMF along the coordinate A is then computed as:

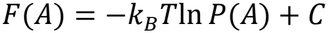

where C is an additive constant. Additionally, the heat capacity at constant volume, C_v_, was derived from the total energy fluctuations:

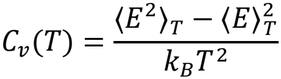

WHAM was applied to calculate the temperature dependence of several structural markers, including β-sheet content, unstructured fraction, interchain hydrogen bonds, and the radius of gyration (Rg) for both monomer and dimer systems, as well as residue-wise PAIR-contact probabilities and PAIR-contact distributions at 310 K.

### Structural and Interaction Analysis

Secondary structures were assigned using the DSSP algorithm,^50^ categorizing residues into β-sheet, helix, turn, and unstructured states. Backbone hydrogen bonds were identified using geometric criteria: a donor–acceptor distance < 0.35 nm and an N–H···O angle ≥ 120°.^51^ For dimer systems, the analysis focused specifically on intermolecular hydrogen bonds to characterize interchain interactions.

Residue–residue contacts were evaluated using side-chain heavy atoms for all non-glycine residues and the Cα atom for glycine. A contact was assigned when any selected atom pair was within 0.6 nm for non-glycine residues or within 0.5 nm for glycine. This criterion was used uniformly for all monomer and dimer contact-frequency analyses. For monomers, intramolecular contact frequencies were calculated from the equilibrated ensembles at 310 K. For dimers, both intra- and interchain contact frequencies were calculated at 310 K. Ensemble-averaged dimer contact maps were calculated from the equilibrated trajectories after exclusion of the initial 250 ns, whereas sampling-window contact maps were calculated over three consecutive 500 ns windows of the full 1.5 μs trajectories to assess changes in contact organization with extended sampling. Detailed comparisons of intra- and intermolecular contact patterns among the four Aβ variants were performed using the final 500 ns of each trajectory.

A PAIR contact was assigned when residue i in chain 1 formed an interchain contact with the corresponding residue i in chain 2, using the same side-chain/Cα contact criterion described above. To exclude isolated same-index contacts, PAIR alignments were required to contain at least two consecutive contacts along the peptide sequence. NPAIR was defined as the total number of residue positions participating in these consecutive PAIR alignments within a given conformation.

### PAIR-contact analysis and free-energy landscapes

To quantify fibril-like intermolecular alignment in the dimer ensembles, we calculated the number of parallel in-register interchain contacts (N_PAIR_), following the framework introduced by Zhang and co-workers.^34^ A PAIR contact was assigned when residue *i* in chain 1 formed an interchain contact with the corresponding residue *i* in chain 2, using the same side-chain/Cα contact criterion described above. To exclude isolated same-index contacts, PAIR alignments were required to contain at least two consecutive contacts along the peptide sequence. N_PAIR_ was defined as the total number of residue positions satisfying this same index interchain contact criterion in a given conformation. The residue-wise PAIR-contact probability represents the probability of a same-index interchain contact at each residue position. The cumulative probability of N_PAIR_ at 310 K was calculated from the WHAM-reweighted N_PAIR_ distribution.

The potential of mean force (PMF) was mapped as a function of total potential energy (E) and the N_PAIR_ at 310 K:

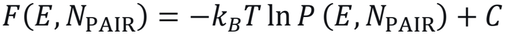

where *P*(*E*, *N*_PAIR_)is the joint probability distribution, *T* = 310 K, *k_B_* is the Boltzmann constant, and *C* is an arbitrary constant. These landscapes were used to identify thermodynamically favorable dimer states with different extents of PAIR alignment and to characterize the organization of the major free-energy basins. Representative conformations associated with selected free-energy basins were extracted from the trajectories by matching the potential energy and N_PAIR_ ranges of the corresponding basins.

### Clustering, Data Analysis, and Visualization

Representative conformations were identified using TTClust.^52^ Clustering was performed on concatenated trajectories of equilibrated conformations sampled at 310 K, using backbone atoms for RMSD-based structural comparison. The Ward linkage method was applied with a target of 10 clusters (command: ttclust -f trajectory.pdb -sr ‘backbone’ -m ward -n 10). The centroid structures of the four most populated clusters were selected for structural interpretation. Additional representative Aβ42 conformations were selected to illustrate long-range contact features observed in the ensemble-averaged contact maps that were not represented among the four most populated clusters (Fig. 1F). Molecular graphics and structural visualizations were generated using VMD.^53^

## Author Contributions statement

## Data Availability statement

## Code Availability statement

