## Supplementary Information for "Molecular mechanisms driving the Arctic E22G-induced amyloidogenicity switch between Aβ40 and Aβ42"

*Email: fding@clemson.edu

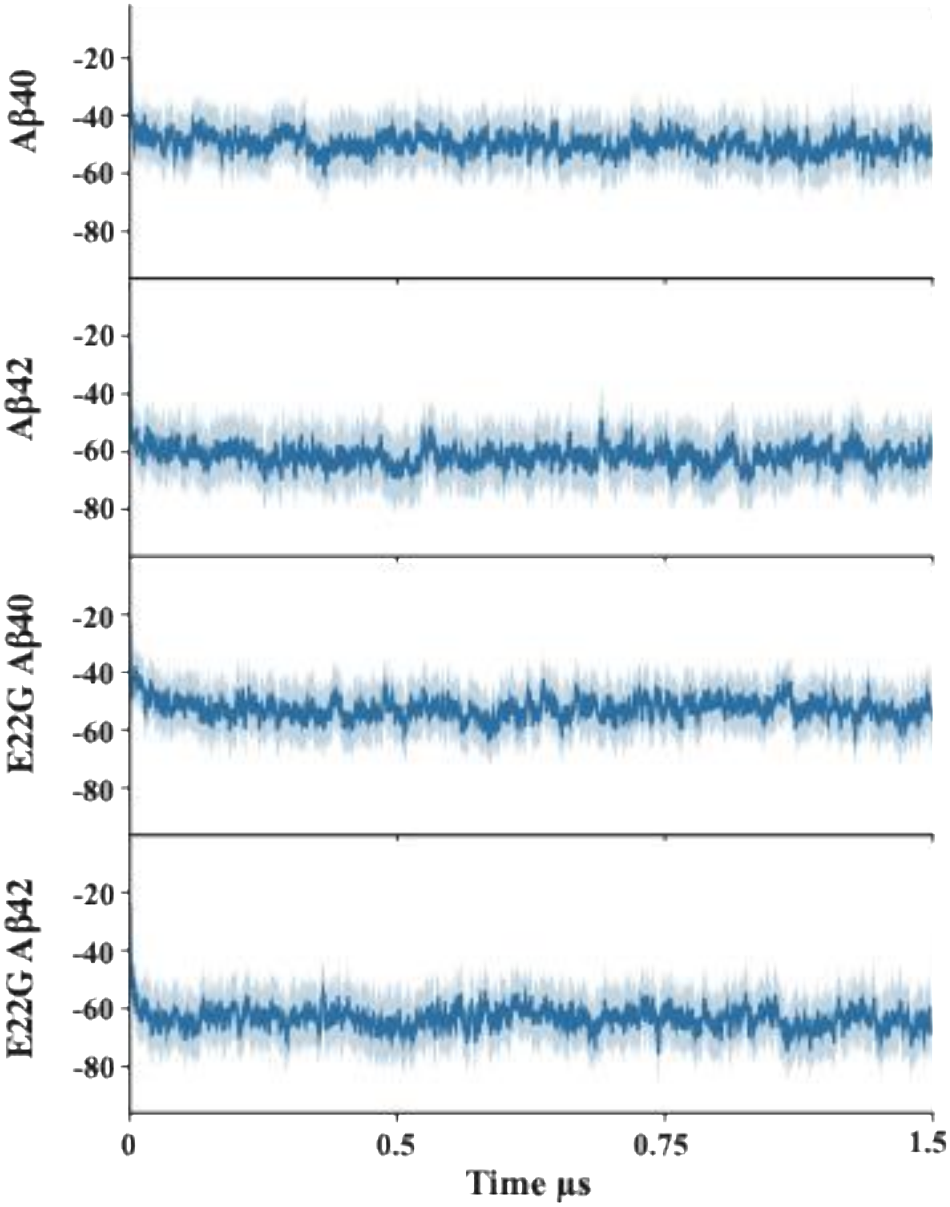


**Fig. S1. Assessment of energetic equilibration for Aβ monomer simulations.** Time evolution of averaged potential energy for Aβ40, Aβ42, E22G Aβ40, and E22G Aβ42 monomer systems over 1.5 μs of RP-DMD sampling. Solid blue lines represent replica-averaged potential energy, and shaded regions indicate ± standard deviation across replicas at each time point. All four systems show stable energy profiles after the initial equilibration period, supporting convergence of the monomer ensembles used for subsequent structural and thermodynamic analyses.

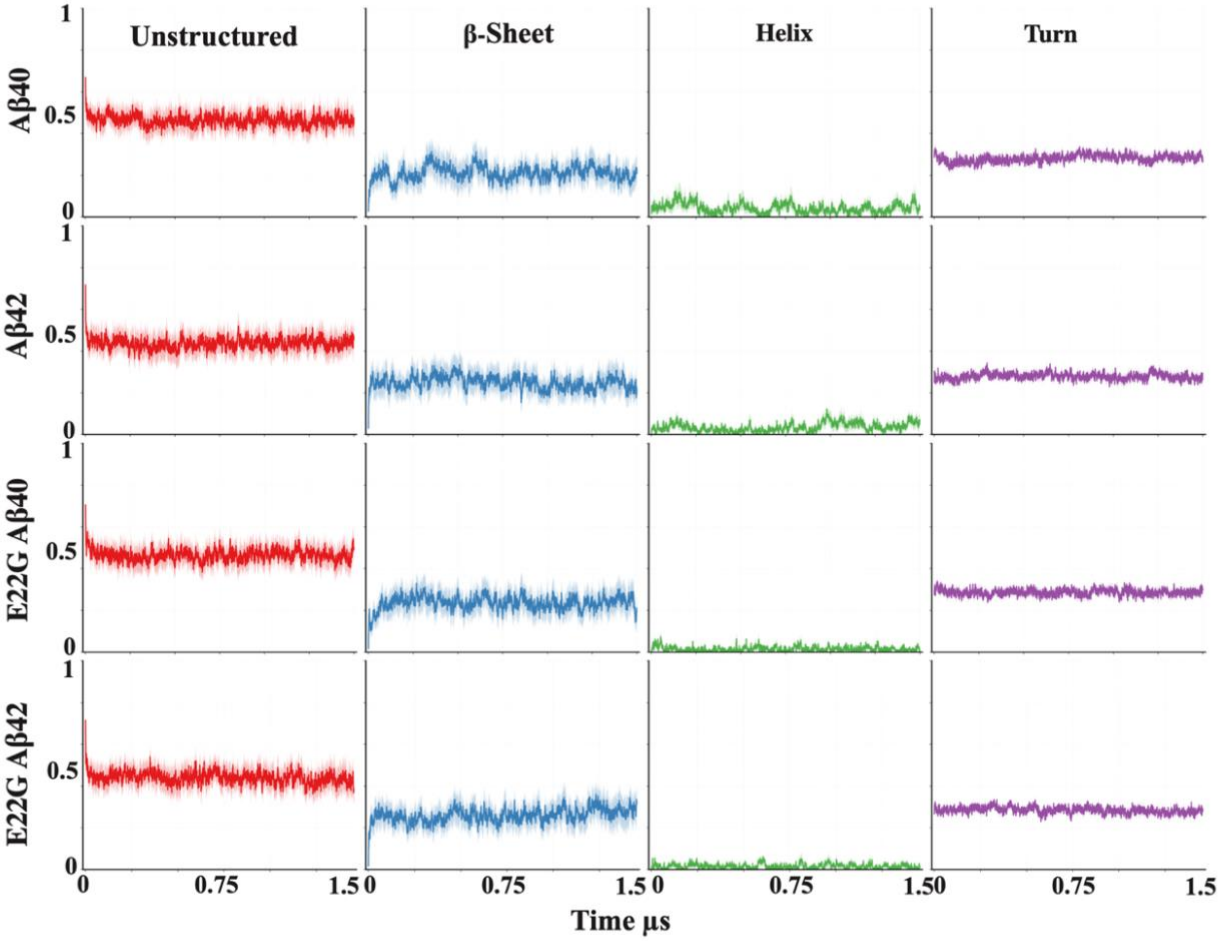


**Fig. S2. Assessment of secondary-structure equilibration for Aβ monomer simulations.** Time evolution of the replica-averaged fractions of secondary structure elements, including unstructured (Left), β-sheet (Middle-left), helix (Middle-right), and turn (Right), for Aβ40 (Top), Aβ42 (Second row), E22G Aβ40 (Third row), and E22G Aβ42 (Bottom). The colored lines represent the average values of each structural category across all replicas. The shaded regions indicate ± standard deviation across replicas at each time point. The stabilization of secondary structure populations over time demonstrates that all monomer systems reach equilibrium within the simulation window, and the equilibrated portions of the trajectories were used for subsequent analyses.

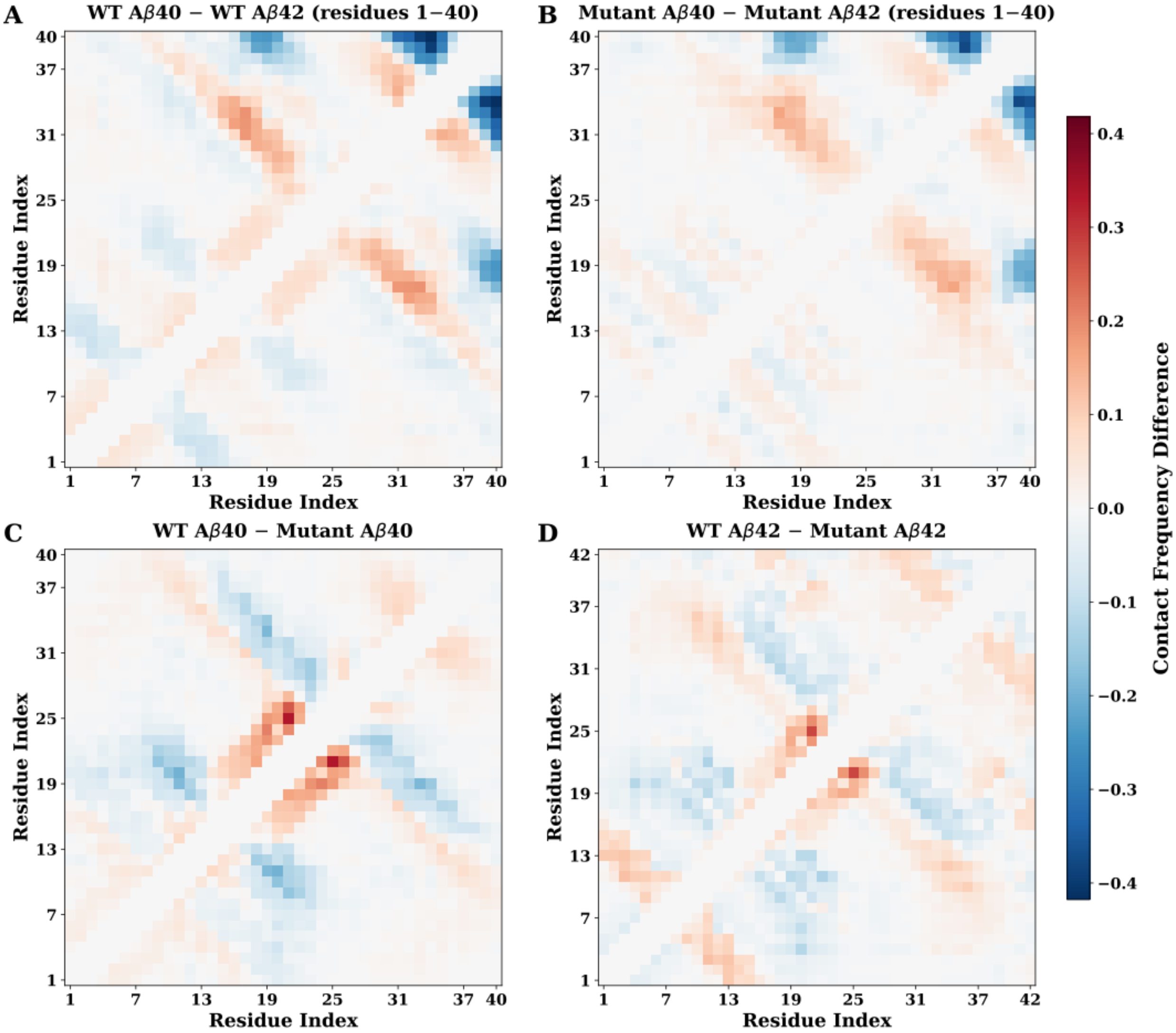


**Figure S3. Differences in monomer intramolecular contact frequencies among Aβ variants at 310 K.** (A) WT Aβ40 minus WT Aβ42 over the common residues 1–40. (B) E22G Aβ40 minus E22G Aβ42 over residues 1–40. (C) WT Aβ40 minus E22G Aβ40. (D) WT Aβ42 minus E22G Aβ42. Positive values indicate contacts enriched in the first system named in each subtraction, whereas negative values indicate contacts enriched in the second system.

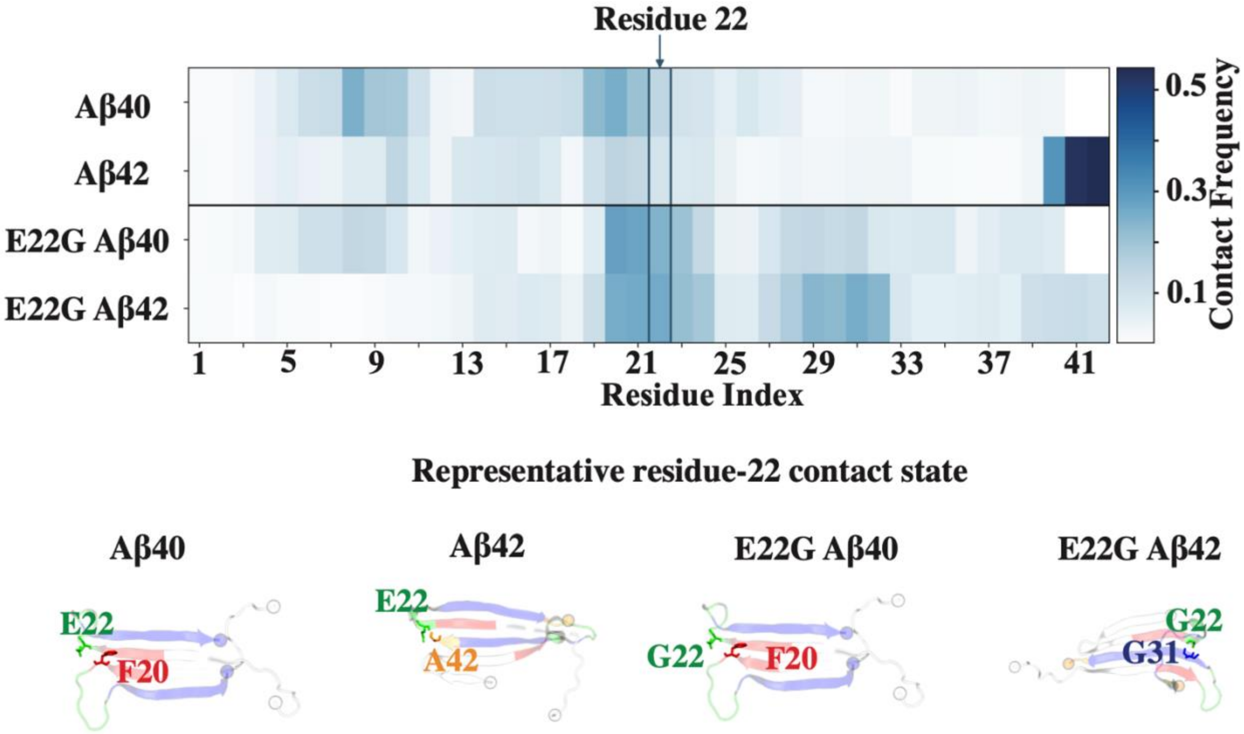


**Figure S4. Residue-22-centered interchain contacts in Aβ dimer ensembles.** Interchain contact frequencies of residue 22 with residues of the partner peptide for Aβ40, Aβ42, E22G Aβ40, and E22G Aβ42 at 310 K. The vertical lines indicate residue 22. Representative residue-22 contact states are shown below the contact-frequency profiles. In WT Aβ40, Glu22 interacts predominantly with the central hydrophobic cluster, represented by its contact with Phe20, whereas in WT Aβ42, Glu22 additionally shows a prominent interaction with the C-terminal residue Ala42. Following the E22G substitution, Gly22 preferentially contacts the central region around Phe20 in E22G Aβ40, while in E22G Aβ42 it interacts with the downstream central region, represented by Gly31. Structures are colored according to sequence regions as defined in Fig. 1: N-terminal region (gray), central hydrophobic cluster (red), central region (green), and C-terminal hydrophobic region (blue); residues 41–42 of Aβ42 are shown in orange.

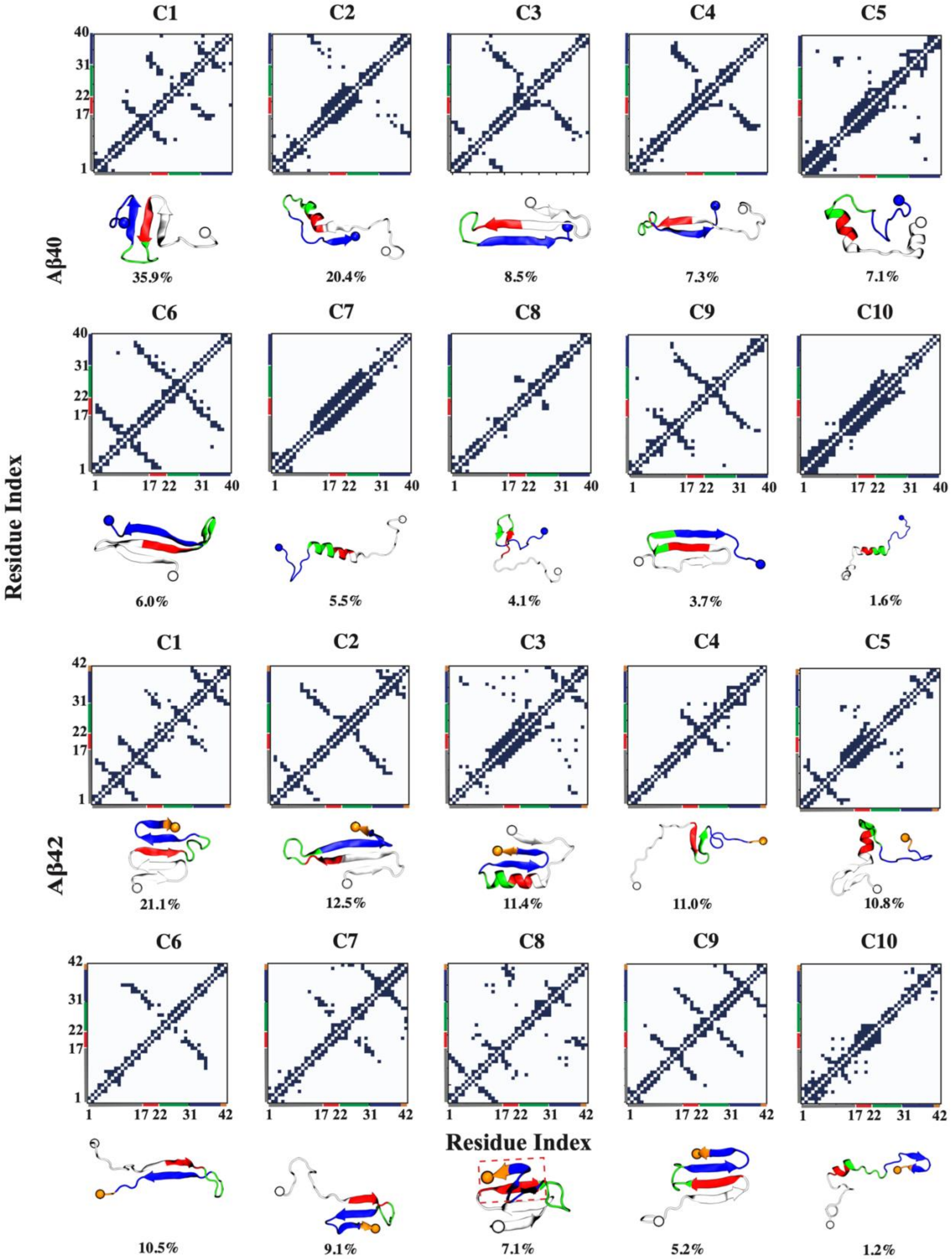


**Figure S5. Cluster-specific intramolecular contact maps and representative structures of WT Aβ40 and WT Aβ42 monomer ensembles.** Binary intramolecular residue–residue contact maps of representative structures from the ten most populated clusters (C1–C10) obtained from the monomer ensembles sampled around 310 K. The corresponding representative structure is shown below each contact map, together with the population of the cluster. Contacts are defined using the distance-based criterion described in Methods and are shown as discrete present/absent interactions for each representative conformation. The cluster-specific maps illustrate the conformational heterogeneity underlying the ensemble-averaged contact frequency maps shown in Fig. 1D. Red dashed boxes identify representative conformations exhibiting the long-range contact arrangements highlighted in the corresponding ensemble-averaged contact map in Fig. 1D. Structures are colored according to sequence region: N-terminal region (gray), central hydrophobic cluster (CHC; residues 17–21, red), central region (residues 22–29, green), and C-terminal region (residues 30–40/42, blue).

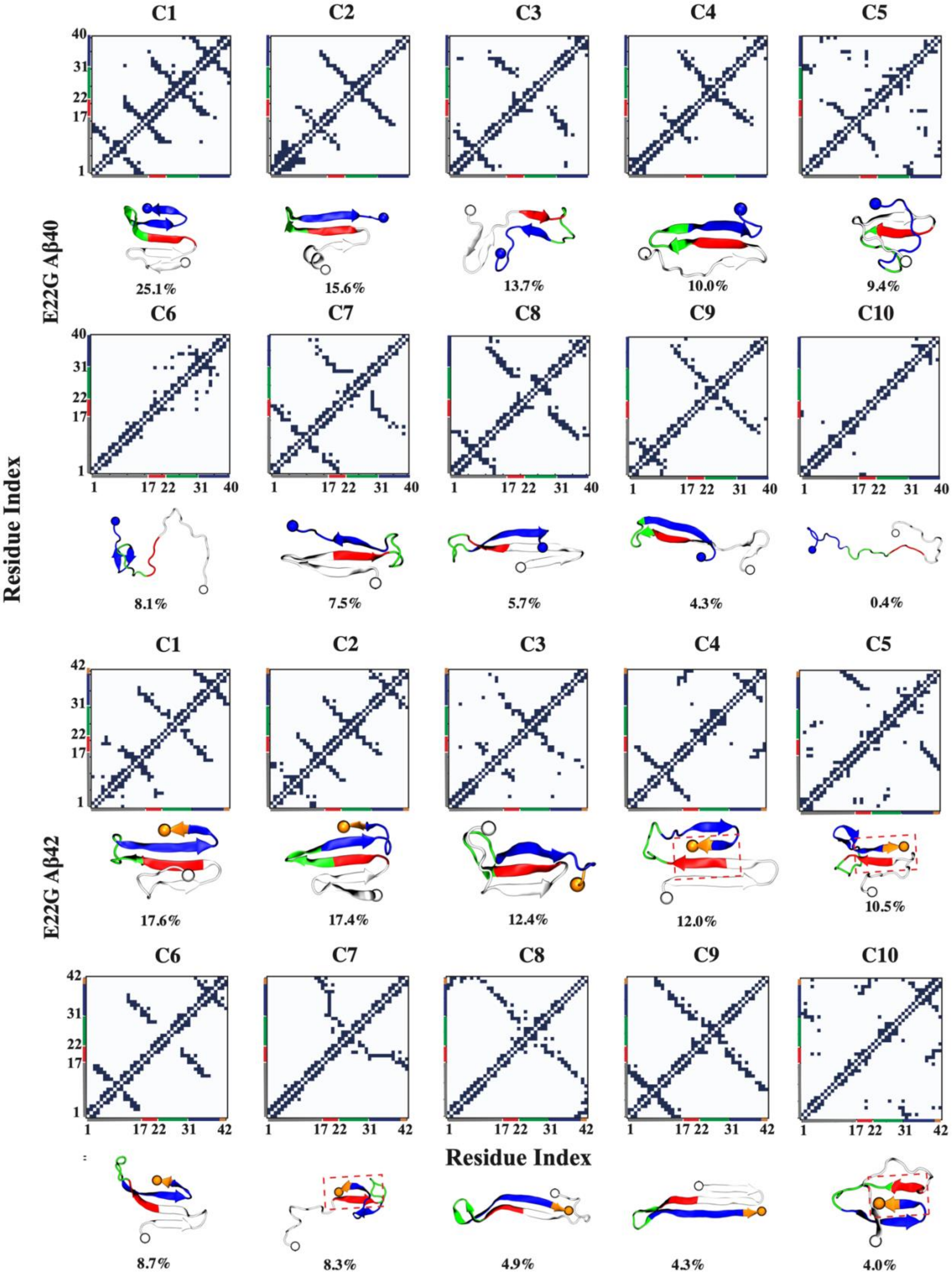

Residue Index
E22G Aβ40
C1
C2
C3
C4
C5
40
31
22
17
1
25.1%
15.6%
13.7%
10.0%
9.4%
C6
C7
C8
C9
C10
40
31
22
17
1
1 17 22 31 40
1 17 22 31 40
1 17 22 31 40
1 17 22 31 40
1 17 22 31 40
8.1%
7.5%
5.7%
4.3%
0.4%
E22G Aβ42
C1
C2
C3
C4
C5
42
31
22
17
1
17.6%
17.4%
12.4%
12.0%
10.5%
C6
C7
C8
C9
C10
42
31
22
17
1
1 17 22 31 42
1 17 22 31 42
1 17 22 31 42
1 17 22 31 42
1 17 22 31 42
Residue Index
8.7%
8.3%
4.9%
4.3%
4.0%

**Figure S6. Cluster-specific intramolecular contact maps and representative structures of E22G Aβ40 and E22G Aβ42 monomer ensembles.** Binary intramolecular residue–residue contact maps of representative structures from the ten most populated clusters (C1–C10) obtained from the E22G Aβ40 and E22G Aβ42 monomer ensembles sampled around 310 K. The corresponding representative structure is shown below each contact map, together with the population of the cluster. Contacts are defined using the distance-based criterion described in Methods and are shown as discrete present/absent interactions for each representative conformation. The cluster-specific maps illustrate the conformational heterogeneity underlying the ensemble-averaged contact frequency maps shown in Fig. 1D. Red dashed boxes identify representative conformations exhibiting the long-range contact arrangements highlighted in the corresponding ensemble-averaged contact map in Fig. 1D. Structures are colored according to sequence region: N-terminal region (gray), central hydrophobic cluster (CHC; residues 17–21, red), central region (residues 22–29, green), and C-terminal region (residues 30–40/42, blue).

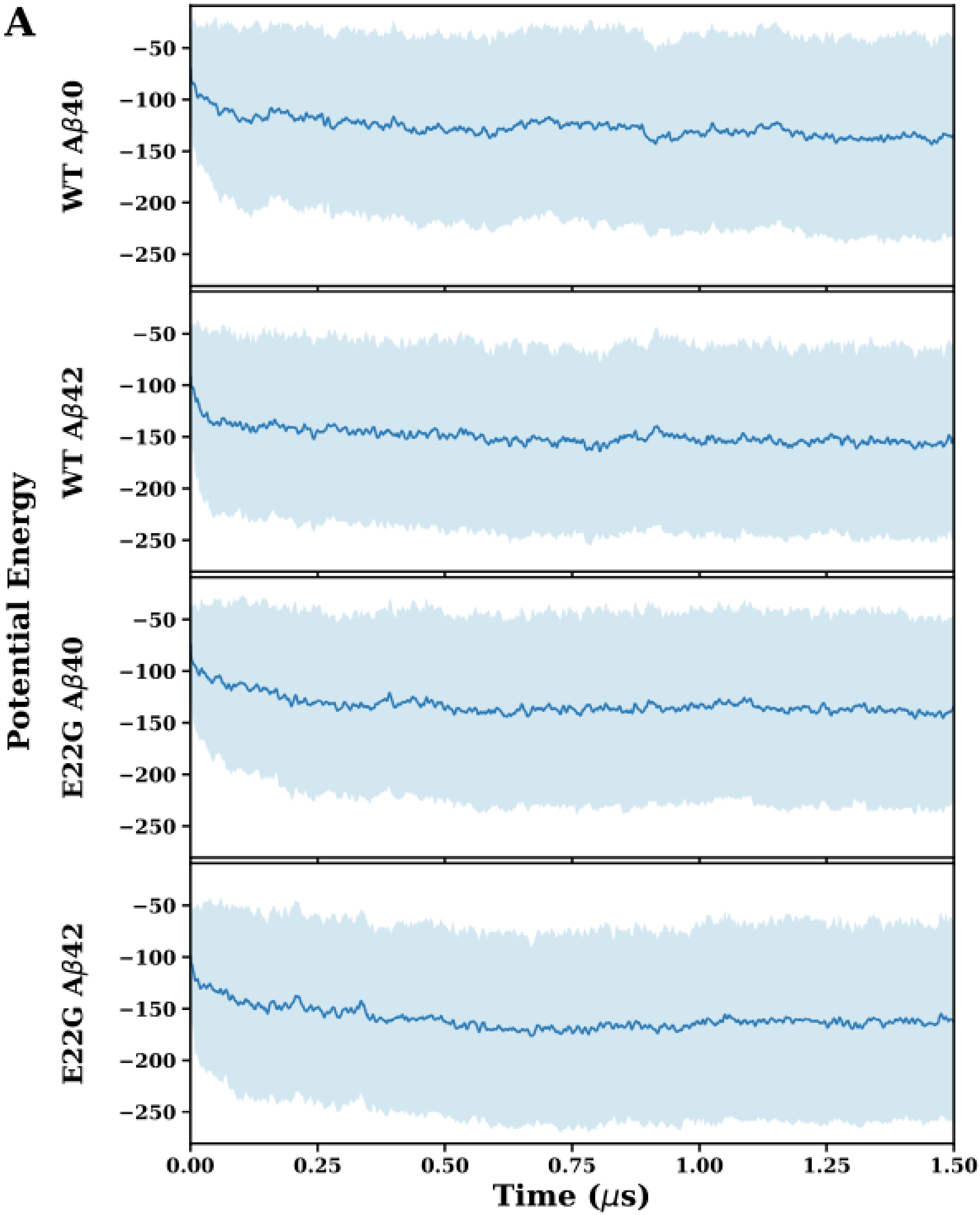


**Figure S7. Time evolution of potential energy during the Aβ dimer rpDMD simulations.** Replica-averaged potential energy is shown as a function of simulation time for WT Aβ40, WT Aβ42, E22G Aβ40, and E22G Aβ42 dimers. Solid lines represent replica-averaged values, and shaded regions the standard deviation. The traces were used to assess relaxation within each system; absolute potential energies were not compared between variants with different peptide lengths.

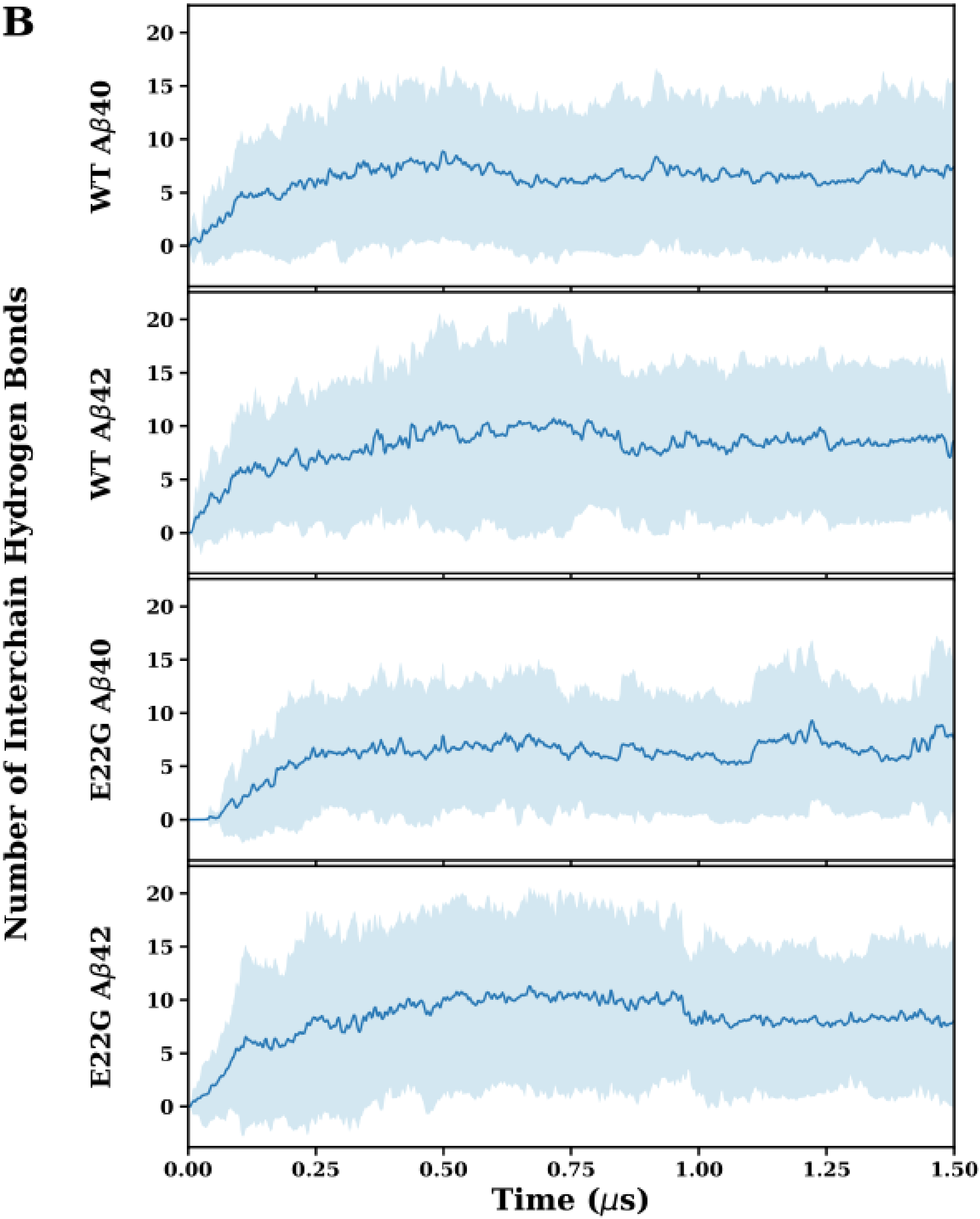


**Figure S8. Time evolution of interchain hydrogen-bond formation during the Aβ dimer rpDMD simulations.** The replica-averaged number of hydrogen bonds between the two peptide chains is shown as a function of simulation time for WT Aβ40, WT Aβ42, E22G Aβ40, and E22G Aβ42 dimers. Solid lines represent replica-averaged values, and shaded regions the standard deviation. The increase from zero reflects association of the two peptides, which were initially separated.

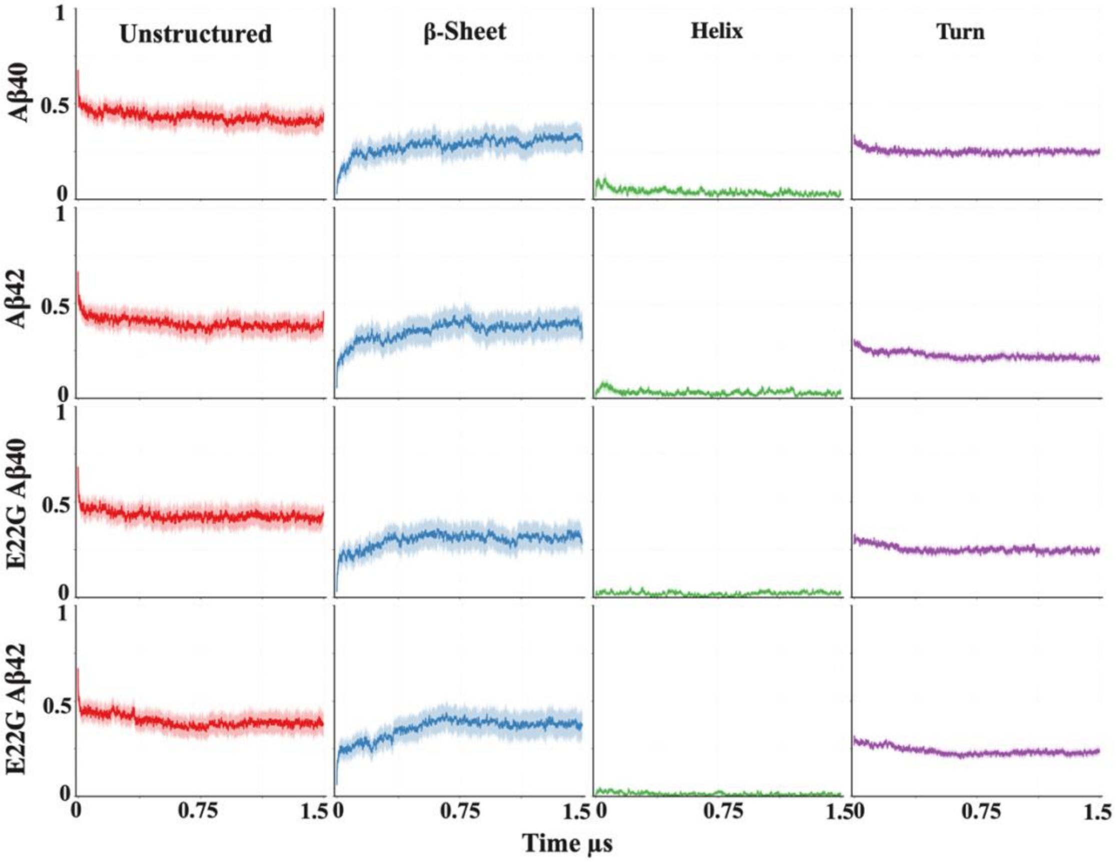


**Figure S9. Assessment of equilibration and convergence for homodimer RP-DMD simulations.** Time evolution of replica-averaged secondary-structure populations (unstructured, β-sheet, helix, and turn) for Aβ40, Aβ42, E22G Aβ40, and E22G Aβ42. Solid lines represent the replica average and shaded regions the standard deviation. All systems reach stable fluctuations after approximately 250 ns, indicating equilibration of the simulated ensembles.

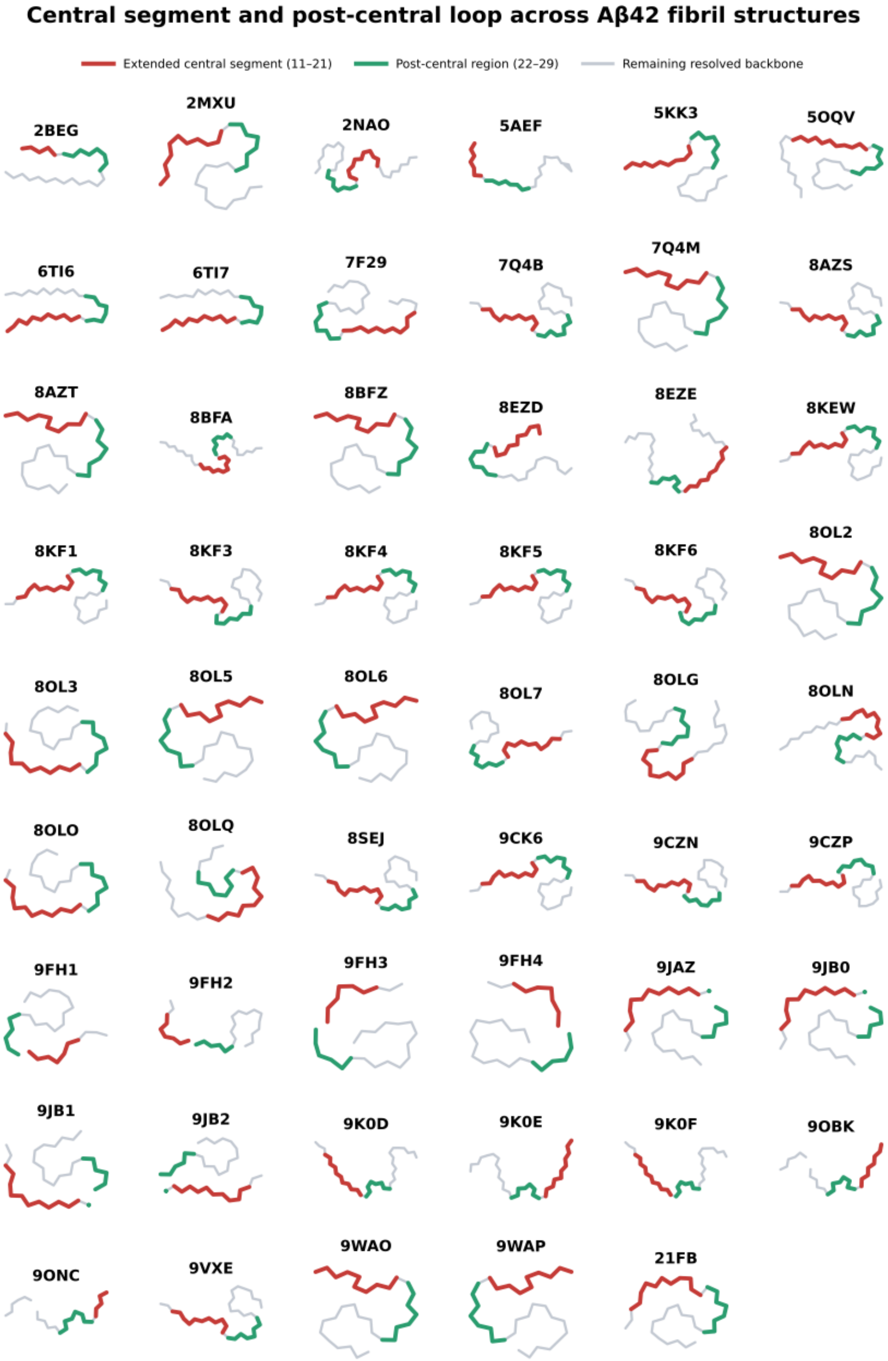


**Figure S10. Central and post-central backbone organization across deposited Aβ42 fibril structures.** Cα traces are shown for 53 deposited Aβ42-related fibril structures. Resolved portions of the extended central segment (residues 11–21) are shown in red, the following post-central region (residues 22–29) in green, and the remaining resolved backbone in light gray. The post-central region adopts a turn- or loop-like conformation in many of the displayed structures, with polymorph-dependent variation in its local geometry. Each structure is labeled by its PDB identifier. Lines connect only consecutively resolved residues.
